# Sampling Depth Drives Mechanism-of-Action Classification Accuracy in a Controlled Cross-Platform Evaluation of Fixed- and Live-Cell Painting

**DOI:** 10.64898/2026.12.15.774172

**Authors:** Edvin Forsgren, David Holmberg, Jonne Rietdijk, Julia Juneblad, Bianca Migliori, Jordi Carreras-Puigvert, Johan Trygg, Pär Jonsson, Gillian Lovell, Ola Spjuth

## Abstract

Image-based morphological profiling can predict compound mechanisms of action (MoA). Fixed-cell Cell Painting is well established, whereas live-cell imaging captures dynamic responses but typically samples few imaging sites per well. Here we compare fixed-cell Cell Painting with two live-cell workflows using distinct dye sets, profiling 71 compounds from six MoA classes in two cell lines under matched conditions. To compensate for limited spatial sampling in live-cell imaging, we introduce temporal aggregation, which pools cells from neighbouring time points into deeper profiles and matches the accuracy of modelling complete trajectories. We show that sampling depth is the strongest design factor: pooling more fields of view or time points per well improves MoA-classification accuracy by approximately 8 percentage points, mainly through more robust profiles at prediction rather than training. Combining label-free and fluorescence imaging outperforms either alone, particularly in live-cell assays. All three datasets are publicly available.

## 1 Introduction

Image-based morphological profiling measures phenotypic changes in cells following chemical or genetic perturbations [1, 2]. Hundreds to thousands of cellular features are extracted from microscopy images, capturing changes in cell morphology, organelle structure, texture, and intensity. Unlike target-based assays, which assess activity related to a predefined protein or pathway, phenotypic profiling measures the integrated cellular response. It can therefore capture diverse responses, including intended activity, off-target effects, cytotoxicity, and mechanism of action (MoA). Cell Painting has been a leading approach for generating such profiles since 2013 [3–6]. In this assay, six dyes label multiple cellular compartments in fixed cells [7], and image-analysis workflows such as CellProfiler [8, 9] extract quantitative features.

Fixed-cell imaging provides a snapshot of the cellular response at a single, predefined time point. Because cells are fixed at the end of the experiment, early, transient, or delayed responses will not be captured. Live-cell imaging can capture these and enables repeated measurements of the same cells over time. To acquire fluorescent information, live-cell imaging requires dyes that can enter living cells, remain stable during imaging, and do not affect cell viability or induce phototoxicity [10]. One alternative is ChromaLIVE™, a proprietary multichromatic dye designed for long-term time-lapse imaging with limited effects on cell viability [11]. Although its cellular targets are not fully defined, it can distinguish treated from untreated cells, with performance improving over time [11, 12]. Alternatively, live-cell-compatible dyes can replace the standard Cell Painting dyes, labelling similar cellular structures without requiring cell permeabilisation. Both approaches also acquire a label-free imaging channel, which may carry additional information relevant to MoA prediction [13]. However, to what degree these modalities are complementary remains largely unestablished.

Specialised workflows such as CellProfiler [8, 9], and more general image-analysis models such as DINO [14, 15], both extract informative features from these images. CellProfiler measures interpretable properties of segmented cells and cellular structures and remains a reference method for Cell Painting. Self-supervised vision transformers, including DINO and its successors, provide an alternative that does not require task-specific training. They capture biologically meaningful morphological variation from unlabelled images [16], match or outperform CellProfiler in drug-target and gene-family classification [17], and generalise across different channel configurations [18], including live-cell time series [19] and label-free images [20]. Both routes therefore yield informative features from fixed and live cells, from fluorescence images, and from label-free imaging.

A morphological profile combines measurements from many cells into a single aggregate profile, typically using a mean or median [21, 22]. Its reliability depends on including enough representative cells. In general, combining more data reduces the influence of noise and makes the underlying biological signal easier to detect. This supports more robust model training and more reliable predictions [23]. For this reason, fixed-cell Cell Painting usually captures several non-overlapping image fields per well, often nine [4, 5]. Combining the measurements from these fields into a whole-well profile produces a more stable and representative result.

For live-cell imaging acquisition speed can vary due to hardware and across image type. While brightfield and fluorescence acquisition are rapid, more detailed images such as the HD Phase contrast acquired by the Incucyte take slightly longer per image. Therefore across different live-cell imaging systems a balance must be struck between the number of sites per well, the number of replicate wells per plate, and imaging frequency. Most protocols therefore acquire one or two sites per well at each time point, accumulating samples over time rather than across space. Imaging one site per well every two hours for 72 hours, for example, produces 37 observations of the same well, compared with nine image fields at a fixed-cell endpoint.

In our previous work, we introduced Live Cell Temporal Profiling (LCTP), which uses models trained at early and late time points to generate predictions across the full time series [24]. Smoothing the predicted trajectories over time and classifying based on the area under the resulting curve allows all 37 time points to contribute to the final prediction. In addition to supporting classification, LCTP retains temporal information, enabling assessment of whether a compound response occurs early or late and whether it is sustained or transient.

Here, we introduce an alternative approach, temporal aggregation (TA). TA combines cells measured at neighbouring time points into a deeper aggregate profile that remains comparable to a fixed-cell endpoint profile. It does not require changes to image acquisition and can be applied retrospectively to any experiment recorded as a time series. Because it produces an ordinary well profile, TA can also precede any downstream analysis. Unlike LCTP, TA is primarily intended to increase the effective sampling depth of an aggregate profile for robust classification, rather than to model the full temporal trajectory of the response. Thus, TA is appropriate when classification is the primary objective, whereas LCTP additionally enables interpretation of response timing, duration, and transient behaviour.

In this study, we investigate factors shared by fixed-cell and live-cell morphological profiling that influence assay performance. A fair investigation must account for both biological and technical sources of variation. Wells on the same plate share batch effects [21, 25], and replicate wells treated with the same compound share properties beyond their MoA. Splitting individual wells between training and test sets therefore risks overestimating performance, because a model can memorise plate- or compound-specific patterns instead of generalising to new data [21]. Reliable performance estimates demand sufficient replication and cross-validation schemes that hold out both complete plates and compounds. Throughout this paper, we therefore report accuracy from cross-validated predictions in which each round holds out an entire plate together with one compound from each MoA class, so that no model sees the test plate or the test compounds during training.

We compare fixed-cell Cell Painting, ChromaLIVE™, and live-cell Cell Painting using a common panel of 71 compounds representing six MoA classes. The experiments include two cell lines and 15 replicate wells per compound. We match compound identities, concentrations, cell lines, seeding density, plate layout, and replicate structure across imaging protocols. Using a common self-supervised image-feature extractor, DINOv3 [15], and with CellProfiler [8, 9] as a reference method for Cell Painting, we evaluate how sampling depth, temporal integration, channel group, and cell line affect MoA classification. We further examine whether the repeated observations available in live-cell imaging can compensate for reduced spatial sampling, either by modelling phenotypic trajectories with LCTP or by generating deeper profiles through TA. Finally, we assess the complementary value of fluorescence and label-free image features.

Together, these analyses examine how experimental design and temporal sampling influence the information content and reliability of morphological profiles. Alongside the quantitative comparisons, we examine selected compounds in depth, to show how differences between methods arise from the underlying images and biological responses. To support further method development and benchmarking, the generated dataset is made publicly available.

## 2 Methods

### 2.1 Study Design

This study was designed as a matched comparative benchmark to assess how experimental and analytical choices affect morphological profile-based mechanism-of-action (MoA) classification. Morphological profiling is performed across an increasingly diverse set of assay formats, imaging modalities and feature-extraction strategies, yet these choices are seldom compared under conditions that hold the remaining variables constant. Using a common compound panel and evaluation framework, fixed- and live-cell imaging, spatial sampling (i.e. the number of imaging sites per well), temporal sampling, imaging modality, and analytical approach were compared.

Experiments were performed at two lab-sites using three assay formats (Fig. 1; Table 2). Fixed-cell Cell Painting [4] was conducted at Uppsala University and imaged on a Squid microscope, acquiring brightfield and five fluorescence channels at nine imaging sites per well at a 48 h endpoint. At Sartorius, Royston, UK, ChromaLIVE™ [11] and live-cell Cell Painting were imaged on an Incucyte® platform, acquiring phase-contrast and fluorescence images from one imaging site per well at 2 h intervals over 72 h. Hereafter, label-free imaging (LFI) denotes brightfield imaging in the fixed-cell assay and phase-contrast imaging in the live-cell assays. Matching applies to the compound panel, concentrations, cell lines, cell seeding, plate layout and replicate structure; staining and instrumentation differ between assay formats and lab-sites.

**Fig. 1.**
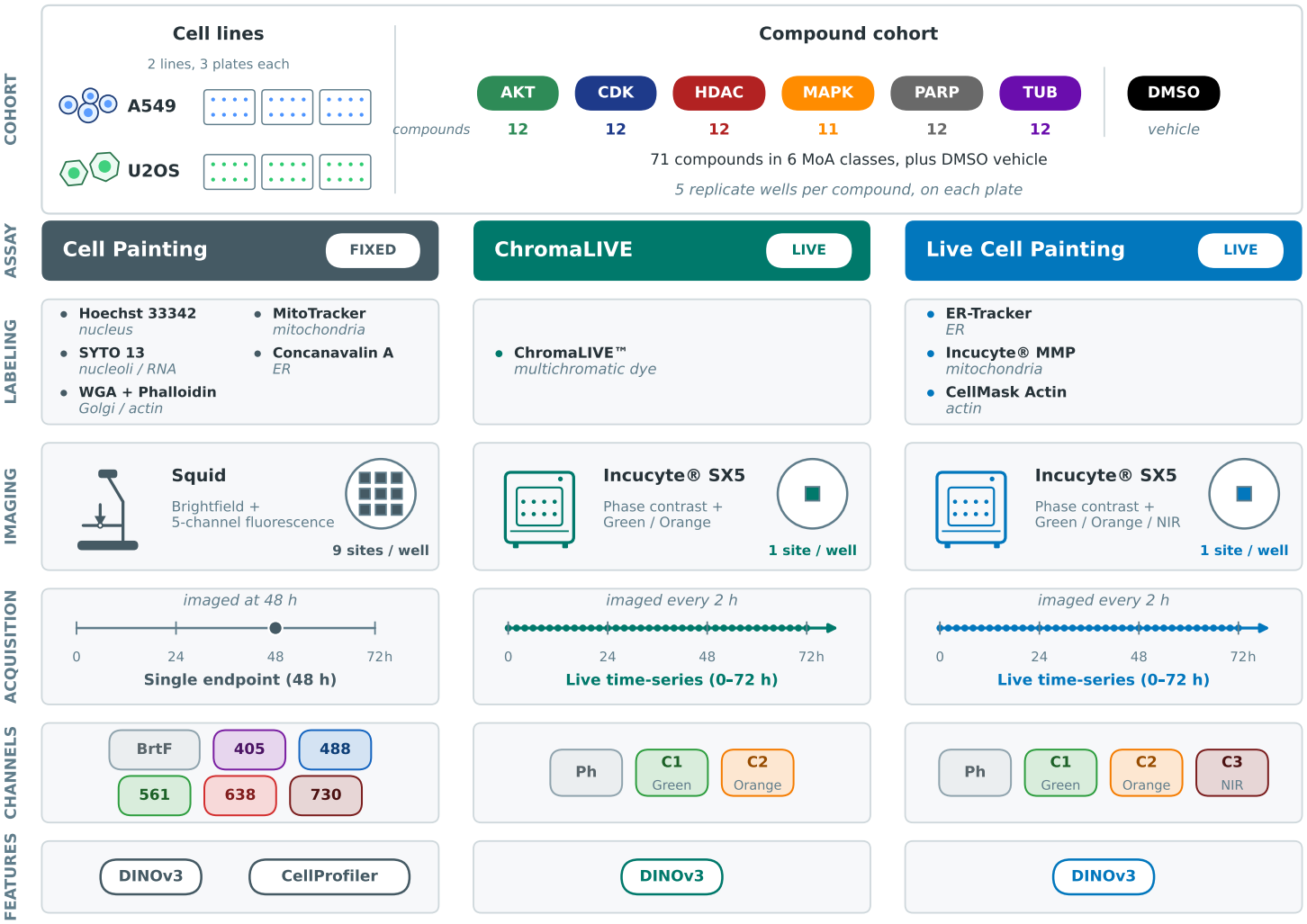
Study design. Seventy-one compounds from six MoA classes, with DMSO as vehicle control, were profiled in A549 and U2OS cells on three plates per cell line and assay, with five replicate wells per compound on each plate. Columns show the three imaging assays: fixed-cell Cell Painting, imaged once at 48 h on a Squid microscope at Uppsala University, and the two live-cell assays, ChromaLIVE™ and live-cell Cell Painting, imaged every 2 h from 0 to 72 h on an Incucyte® SX5 at Sartorius. Rows give, for each assay, the dyes and the compartments they label, the imaging system, the acquisition schedule, the imaging channels coloured by excitation wavelength (grey for the label-free channel: brightfield in the fixed-cell assay, phase contrast in the live-cell assays) and the feature extractors. DINOv3 features were extracted for every assay; CellProfiler features were additionally extracted from the fixed-cell fluorescence channels.

The following design was applied in full to each of the three assays. Two human cell lines, A549 and U2OS, were treated with 71 compounds representing six MoA classes: AKT inhibitor (AKT), CDK inhibitor (CDK), HDAC inhibitor (HDAC), MAP kinase inhibitor (MAPK), PARP inhibitor (PARP) and tubulin polymerisation inhibitor (TUB). The panel included 12 compounds per class, except for MAPK inhibitors, for which 11 were included. Each compound was administered at a concentration selected to elicit a phenotypic response without overt toxicity, so that MoA classes are not separated by differences in potency alone. DMSO vehicle controls were included throughout. Compounds were distributed across three plates per cell line, with five wells per compound on each plate, yielding 15 replicate wells per compound: five technical replicates within a plate and three biological replicates across separately prepared plates. Plate layouts were generated using PLAID [26] and kept consistent across conditions, so that well position is not confounded with any factor under comparison.

This design enabled comparisons between fixed- and live-cell imaging, one and nine imaging sites per well, individual live-cell timepoints and temporally aggregated profiles, label-free and fluorescence information, and their combination. Live Cell Temporal Profiling was additionally used to assess whether temporal trajectories provide information beyond that available from individual timepoints or temporally aggregated profiles [24].

A common DINOv3-based [15] feature-extraction and MoA-classification workflow was applied across datasets to support comparable evaluation across assay formats and imaging modalities. Because the assays differ in the number and identity of their fluorescence channels, each channel was encoded independently by the pretrained model and the resulting per-channel embeddings concatenated, so that datasets of differing channel configuration can be compared on equal terms and the contributions of label-free and fluorescence information separated. Fixed-cell Cell Painting fluorescence images were additionally analysed using CellProfiler [8, 9] as an assay-specific reference approach. Overall, the matched design enabled paired comparisons of individual experimental and analytical factors on MoA-classification performance while minimising confounding from differences in compound panel, plate layout and classification framework.

### 2.2 Cell Culture and Compound Treatment

A549 (lung adenocarcinoma, ATCC #CCL-185) and U2OS (osteosarcoma, ATCC #HTB-96) cells were used at both lab-sites. A549 cells were cultured in F-12K and U2OS cells in DMEM, each supplemented with 10 % (v/v) heat-inactivated fetal bovine serum and 1 % (v/v) penicillin-streptomycin; suppliers and catalogue numbers are given in Table 1. Cells were maintained under standard conditions (37 °C, 5 % CO_2_) and tested for *Mycoplasma* using the luminescence-based MycoAlert kit (Lonza #LT07-218). Upon reaching 80-90 % confluence, cells were washed with phosphate-buffered saline, detached using TrypLE Express in the fixed-cell assay or trypsin-EDTA in the live-cell assays, and reseeded into fresh complete medium in T75 flasks.

**Table 1.**
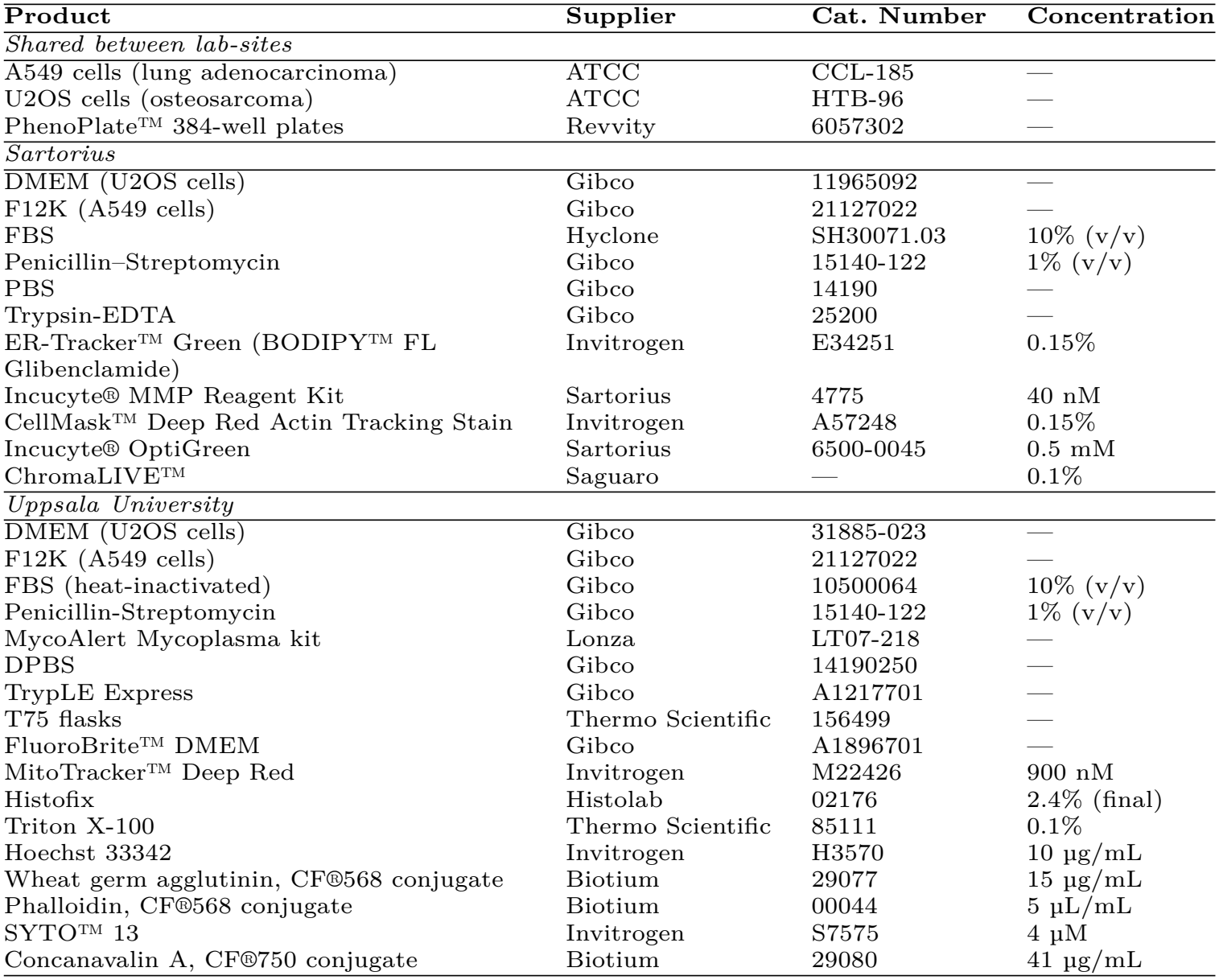
Reagent and consumable details. The same cell line stocks were used at both lab-sites: U2OS was shipped from Uppsala University to Sartorius and A549 from Sartorius to Uppsala University.

Compounds were solubilised in DMSO or water at 10 mM stock concentration and spotted into 384-well PhenoPlates (Revvity #6057302) in nanolitre volumes with an Echo acoustic liquid handler by the SciLifeLab Compound Center (CBCS, Solna, Sweden), then stored at *−*20 °C until use.

Each plate carried five wells per compound and three replicate wells for each of three positive controls; the remaining wells contained 0.13 % (v/v) dimethyl sulfoxide (DMSO) as vehicle control, and all wells were normalised to this DMSO concentration. In the fixed-cell assay the four corner wells of each plate were neither seeded nor imaged, so those plates contribute 380 rather than 384 analysed wells (Table 2). Cell seeding and staining were performed at each lab-site by a single operator. Three plates were prepared per cell line and assay and imaged on separate days.

**Table 2.**
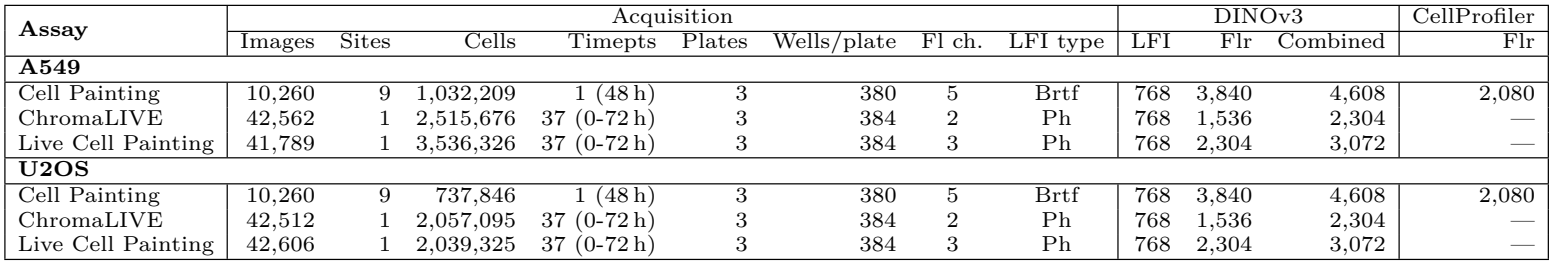
Overview of the three imaging assays and their feature sets. Acquisition columns report the number of acquired image fields, imaging sites per well, single cells profiled (summed over the 0-72 h window at 2 h intervals for the live-cell assays), timepoints, plates, wells per plate, fluorescence channels and the label-free channel. LFI = label-free imaging: brightfield for fixed-cell Cell Painting and phase contrast for the live-cell assays. Feature-set columns give the number of features, where Flr is the fluorescence channels and Combined is LFI together with fluorescence (DINOv3: 768 per channel; CellProfiler: morphological features, defined only for the fixed-cell fluorescence channels). For Cell Painting, # images and cells are counted from DINOv3 single-cell crops.

| **Assay** | Acquisition |  |  |  |  |  |  |  | DINOv3 |  |  | CellProfiler |
|  | Images | Sites | Cells | Timepts | Plates | Wells/plate | Fl ch. | LFI type | LFI | Flr | Combined | Flr |
|---|---|---|---|---|---|---|---|---|---|---|---|---|
| **A549** |  |  |  |  |  |  |  |  |  |  |  |  |
| Cell Painting | 10,260 | 9 | 1,032,209 | 1 (48 h) | 3 | 380 | 5 | Brtf | 768 | 3,840 | 4,608 | 2,080 |
| ChromaLIVE | 42,562 | 1 | 2,515,676 | 37 (0-72 h) | 3 | 384 | 2 | Ph | 768 | 1,536 | 2,304 | — |
| Live Cell Painting | 41,789 | 1 | 3,536,326 | 37 (0-72 h) | 3 | 384 | 3 | Ph | 768 | 2,304 | 3,072 | — |
| **U2OS** |  |  |  |  |  |  |  |  |  |  |  |  |
| Cell Painting | 10,260 | 9 | 737,846 | 1 (48 h) | 3 | 380 | 5 | Brtf | 768 | 3,840 | 4,608 | 2,080 |
| ChromaLIVE | 42,512 | 1 | 2,057,095 | 37 (0-72 h) | 3 | 384 | 2 | Ph | 768 | 1,536 | 2,304 | — |
| Live Cell Painting | 42,606 | 1 | 2,039,325 | 37 (0-72 h) | 3 | 384 | 3 | Ph | 768 | 2,304 | 3,072 | — |

### 2.3 Fixed-Cell Imaging

Fixed-cell Cell Painting was performed at Uppsala University following the established protocol [4] with minor adaptations. Liquid dispensing was performed with a BioTek MultiFlo FX and washing steps with a BlueWasher (Blue Cat Bio). A UR10 robotic arm transferred plates between the incubator, plate hotel, washer and dispenser, coordinated through a custom scheduling system (https://github.com/pharmbio/aros). In brief, MitoTracker Deep Red (Invitrogen #M22426) pre-warmed in FluoroBrite DMEM (900 nM, Gibco #A1896701) was added at 20 µL/well and incubated for 30 min. Cells were then fixed with 2.4 % Histofix, which was diluted from 6 % with culture medium and MitoTracker solution, for 30 min. Permeabilisation and multiplex staining were performed with 0.1 % Triton X-100 (Thermo Scientific #85111), Hoechst 33342 (10 µg/mL, Invitrogen #H3570), wheat germ agglutinin CF555 (15 µg/mL, Biotium #29076), phalloidin CF568 (5 µL/mL, Biotium #00044), SYTO 13 (4 µM, Invitrogen #S7575) and concanavalin A CF750 (41 µg/mL, Biotium #29080) for 20 min. Plates were washed once with PBS and stored at 4 °C prior to imaging. Staining and fixation were performed 48 h after compound addition, so that the fixed-cell dataset constitutes a single 48 h endpoint.

Plates were imaged on a Squid widefield high-throughput microscope (Cephla) equipped with a 20× objective and laser-based autofocus. Five fluorescence channels were acquired: 385/405 nm (Hoechst), 470/488 nm (SYTO 13), 555/561 nm (phalloidin and wheat germ agglutinin), 640/665 nm (MitoTracker) and 730/750 nm (concanavalin A). Brightfield images were acquired in the same session and serve as the label-free channel for this assay. Nine non-overlapping fields of view per well were captured at a single focal plane.

### 2.4 Live-Cell Imaging

Live-cell imaging was performed at Sartorius (Royston, UK) using two assays, ChromaLIVE™ [11] and live-cell Cell Painting. Prior to assay, compound plates were thawed for 30 min at room temperature in a sterile biological safety cabinet, and the fluorescent reagents ER-Tracker™ and CellMask™ Actin were reconstituted in DMSO according to the manufacturers’ protocols. Cells were harvested on the day of assay by aspiration of medium, washing with 10 mL PBS and addition of 1.5 mL trypsin-EDTA. Once detached, cells were resuspended in fresh medium and counted (Invitrogen Countess 3 FL). Cell suspensions were prepared in 50 mL centrifugation tubes at 2.5×10^4^ cells/mL (13 mL per plate) and labelling reagents were added at the concentrations recommended by the manufacturers (Table 1): either ChromaLIVE™, or a combination of ER-Tracker™ Green, Incucyte® MMP reagent, CellMask™ Deep Red Actin stain and Incucyte® OptiGreen for live-cell Cell Painting. After mixing, the suspension was dispensed into the 384-well compound plates at 30 µL/well using a manual multichannel pipette, giving 750 cells per well. Plates were centrifuged for 1 min at 100×g to sediment cells to the bottom of the well.

Plates were then placed into an Incucyte® SX5 equipped with a Green/Orange/NIR optical module. Phase-contrast and fluorescence images were acquired at 20× magnification from a single imaging site per well every 2 h for 72 h. Phase contrast serves as the label-free channel for these assays. ChromaLIVE™ yields two fluorescence channels and live-cell Cell Painting three (Table 2).

### 2.5 Single-Cell Segmentation and Cropping

For the live-cell assays, single-cell segmentation masks were obtained from the label-free Incucyte® AI Cell Health Analysis module [27–29], which segments and classifies cells from the phase-contrast channel without requiring fluorescence. Only cells classified as live were retained for feature extraction, so that the profiles describe the morphology of the responding population rather than debris and dead cells. For the fixed-cell assay, segmentation was performed with Cellpose-SAM [30], a pretrained model within the Cellpose framework built on the Segment Anything Model architecture, which provides instance-level masks directly from microscopy images without task-specific retraining. Segmentation was performed once per well image and the resulting masks applied to all channels, preserving spatial alignment across channels. Segmentation for the CellProfiler reference pipeline was performed separately using the Cellpose2 model cyto2 embedded in CellProfiler4.2.5. (Section 2.6).

An identical cropping procedure was applied to both assay formats. For each segmented cell, the mask bounding box was dilated by a 5-pixel buffer and the corresponding region extracted from every channel. Cells intersecting the image border were excluded. Pixels outside the segmented cell outline were set to zero, so that each crop shows one cell against an empty background with neighbouring cells removed. Crops were placed centred in a fixed-size window and padded rather than rescaled, preserving the true size of each cell. Cells larger than the window were retained and centred within it rather than excluded, which affected 0.6-2.6 % of cells in the live-cell assays and 2.2-3.4 % in the fixed-cell assay (Supplementary Table S4).

The window was set per assay to account for the difference in optical sampling between the two microscopes: 224 × 224 pixels for the live-cell assays and 352 × 352 pixels for the fixed-cell assay. Both are integer multiples of the 16 × 16 patch size of the feature extractor. At a common 224-pixel window the fixed-cell assay would have clipped 20-35 % of cells (Supplementary Table S4).

### 2.6 Feature Extraction

Single-cell crops were embedded using DINOv3 [15], a self-supervised vision transformer, following the approach of our previous work [24] with a later DINO model substituted for the one used there. The dinov3_vitb16 model was used with its publicly released pretrained weights, in inference mode and without fine-tuning. DINOv3 takes a three-channel input. Each imaging channel was therefore replicated across the three inputs and embedded separately, giving a 768-dimensional vector per channel, and the per-channel vectors of a cell were concatenated. Feature sets are therefore 768 dimensions for LFI and 768×*n* for *n* fluorescence channels (Table 2), and datasets with different channel configurations remain directly comparable. For the live-cell assays, background subtraction was applied to the fluorescence channels. For all fluorescence channels across assays, intensities were min-max scaled to the unit interval over the full detector range and standardised using the global mean and standard deviation of the channel.

As an assay-specific reference, hand-crafted morphological features were extracted from the fixed-cell Cell Painting fluorescence channels using CellProfiler [8, 9], the configuration for which its pipeline is designed. Segmentation within this pipeline used the Cellpose cyto2 model [31] embedded in CellProfiler, and features describing the intensity, shape, texture and size of the Nuclei, Cytoplasm and Cells compartments were extracted.

### 2.7 Well-Level Profiles and Plate Normalisation

Single-cell embeddings were aggregated to well-level profiles by taking the per-feature median across all cells within a well. For the fixed-cell assay, cells from all nine imaging sites of a well were pooled before this aggregation, giving one profile per well; a variant using only a single site was constructed in the same way to support the spatial-sampling comparison. For the live-cell assays, aggregation was performed per well and timepoint, giving one profile per well and timepoint. The median was used throughout in preference to the mean, as it is insensitive to the heavy-tailed single-cell feature distributions produced by segmentation errors and outlier cells.

Well-level profiles were then z-score normalised within each plate using the vehicle controls. For every feature, the mean and standard deviation across the DMSO wells of a plate were computed, and all wells on that plate were centred and scaled by these values:

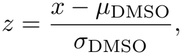

where *µ*_DMSO_ and *σ*_DMSO_ denote the mean and standard deviation of the DMSO controls, respectively. This places every profile on a common scale of standard deviations from the plate-specific control population and removes systematic plate-to-plate and platform-specific offsets prior to model training [25]. All downstream analyses operate on these normalised profiles.

### 2.8 Temporal Aggregation

The live-cell assays image a single site per well, so each individual timepoint samples fewer cells than a nine-site fixed-cell acquisition. Temporal aggregation (TA) uses the time dimension in place of additional imaging sites: cells observed at neighbouring timepoints are pooled before aggregation, in the same way that cells from several fields of view are pooled in a fixed-cell acquisition. Pooling reduces both biological and technical variation in the median well profile, including variation in cell-cycle state and variation introduced by segmentation and feature extraction, so that differences between profiles more closely reflect treatment effects.

For a given well, all single cells imaged at the nine timepoints spanning 40-56 h were pooled and the per-feature median taken across this combined population, giving one aggregated profile per well. This window is centred on 48 h, so the resulting profile is directly comparable to the 48 h endpoint of the fixed-cell assay. Nine timepoints were chosen for two reasons: nine imaging sites per well is a common baseline for Cell Painting, and nine timepoints at 2 h intervals span 16 h, which is short relative to the timescale on which the compound responses develop.

TA is used here as a means of collapsing more cells into a single profile, not as a time-series representation, and TA profiles therefore enter only the single-timepoint analysis.

### 2.9 MoA Classification

A single neural network architecture with a fixed set of training hyperparameters was used identically across all assays, feature extractors, channel subsets and cell lines. The network is a multilayer perceptron with two hidden layers of 512 and 256 units, LeakyReLU activations and a dropout rate of 0.5, taking a normalised well-level profile as input and producing one linear output per MoA class. It was trained with AdamW, a learning rate of 4 × 10^*−*4^, weight decay of 0.01, a batch size of 64, mean squared error loss and 200 epochs, against one-hot encoded MoA targets.

Because the output layer is linear and no softmax is applied, the network acts as a soft classifier: its outputs are continuous, graded scores rather than a normalised probability distribution, and a well may score highly for more than one MoA. Following our previous work [24, 32], the output for a given MoA is referred to as the equivalence (Eq.) score of that well for that MoA, and quantifies how closely the morphological profile of the well resembles the profile characteristic of that MoA relative to the vehicle controls. The Eq. score is the unit of all results reported below. All experiments were generated from a single configuration template in which only dataset- and run-level parameters vary, so that any difference in classification performance is attributable to the input representation rather than to model selection or hyperparameter tuning.

### 2.10 Live Cell Temporal Profiling

As an alternative to TA, Live Cell Temporal Profiling (LCTP) [24] exploits the time dimension to characterise the pharmacodynamics of a compound, that is, what a drug does to cells and how that changes over time. Separate models are trained on data from designated time windows and each is applied across the full time series. In this study two models were trained per cross-validation round: an early model on data from 6–14 h and a late model on data from 46–54 h.

Applying these models to every timepoint gives, for each well and MoA, an Eq. score at each timepoint; this trajectory is the Eq. profile. Profiles were smoothed with an exponentially weighted moving average (EWMA), using an alpha value of 0.2, and summed over time to give an Eq. sum per MoA, which is the quantity used for time-series classification. TA was not applied within the LCTP windows: LCTP already predicts at all timepoints and smooths the resulting profile, and pooling five or nine consecutive timepoints beforehand changes accuracy on average by about one percentage point (Supplementary Table S12).

### 2.11 Cross-Validation and Detection Limits

To assess generalisation to previously unseen compounds measured on previously unseen plates, we used a plate- and compound-stratified cross-validation scheme separately for each cell line. In each cross-validation round, one plate was held out for testing and one compound from each MoA group was simultaneously withheld. The test set comprised wells treated with the withheld compounds on the held-out plate. Models were trained on the remaining plates after excluding wells treated with the withheld compounds, as described in [24]. Thus, the test plate and test compounds were not used for model fitting in the corresponding round. Iteration across plates and compound indices produced **P×C** rounds per cell line, where **P** is the number of plates and **C** is the number of compounds per MoA group. Each compound-treated well received one out-of-fold prediction, and these cross-validated predictions were used throughout the study. For each plate, features were normalised relative to the DMSO control wells on that plate.

In single-timepoint analyses, each well was assigned to the MoA with the highest Eq. score at the selected endpoint. In LCTP analyses, each well was assigned to the MoA with the highest Eq. sum, calculated from the integrated early and late Eq. profiles as described above. To limit assignment of weak or ambiguous compound responses, MoA-specific detection limits were derived from DMSO control wells in the cross-validated test sets. For each MoA, the detection limit was defined as the 90th percentile of the corresponding DMSO Eq. score for single-timepoint analysis or DMSO Eq. sum for LCTP analysis. A compound-treated well was assigned to its highest-scoring MoA only if that score exceeded the relevant MoA-specific detection limit; otherwise, it was assigned to the DMSO class.

Accuracy was calculated using compound-treated wells from the six MoA classes only; DMSO control wells were excluded from the accuracy denominator. A compound-treated well assigned to DMSO because it did not exceed the detection limit was counted as an incorrect MoA prediction. This evaluation therefore assesses both correct MoA assignment and whether the response was sufficiently distinct from vehicle controls to exceed the predefined detection limit. We refer to the resulting accuracy as DMSO-gated accuracy.

### 2.12 Statistical Comparison of Design Factors

Design factors were compared using matched analytical configurations. A configuration was defined by assay, cell line, feature extractor, channel group, sampling depth, and temporal-integration method. For each configuration, the MoA classifier was trained and evaluated separately using the same cross-validation splits across matched configurations. The results are given in (Table 4).

For each comparison, configurations were paired when they differed only in the factor under investigation. Assay was held constant in all comparisons. Cell-line comparisons were matched across all other settings. Sampling-depth comparisons (N=9 versus N=1) included fixed-cell and live-cell assays, where N denotes imaging sites for fixed-cell data and aggregated time points for live-cell data. Temporal-integration comparisons (LCTP versus N=1 or N=9) were restricted to live-cell assays. Channel-group comparisons contrasted LFI, Flr, and combined channels while holding all other settings constant. Matched total accuracies were compared using two-sided Wilcoxon signed-rank tests. The seven comparisons were specified before analysis. Effect sizes were calculated as paired Cohen’s *d*;

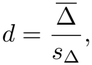

where Δ is the paired accuracy difference, defined as the first-listed configuration minus the second-listed configuration, and *s*_Δ_ is the sample standard deviation of these differences. Thus, positive values indicate higher accuracy for the first-listed configuration. Table 4 reports the number of matched pairs, unweighted mean accuracies, paired Cohen’s *d*, and p-values.

## 3. Results

### 3.1 Datasets and Analysis Conditions

The benchmark comprises three imaging assays acquired at two lab-sites, each covering the same 71-compound panel in both A549 and U2OS cells (Table 2). Fixed-cell Cell Painting contributes a single 48 h endpoint imaged at nine sites per well, yielding 1,032,209 profiled cells in A549 and 737,846 in U2OS. The two live-cell assays each contribute 37 timepoints spanning 0-72 h from one site per well, and together account for the majority of the 11.9 million single-cell crops in the study. The assays differ in fluorescence content: five channels for fixed-cell Cell Painting, three for live-cell Cell Painting and two for ChromaLIVE, alongside a label-free channel in every case.

Three axes are varied within this material, and the terms used for them recur throughout. *Feature extractor* is DINOv3 for every assay and channel group, with CellProfiler applied additionally to the fixed-cell fluorescence channels. *Channel group* refers to the features supplied to the classifier: label-free imaging alone (LFI, 768 features), fluorescence alone (Flr, 768 features per fluorescence channel), or their concatenation (Combined). *Sampling depth* refers to how many samples of a well contribute to its profile: *N* = 1 is a single field of view at a single timepoint, and *N* = 9 pools nine samples. For the fixed-cell assay those nine samples are nine imaging sites; for the live-cell assays they are nine timepoints spanning 40-56 h, centred on 48 h to match the fixed-cell endpoint. LCTP denotes the time-series analysis, in which early and late models are applied across the full trajectory.

DINOv3 is the common feature extractor across all assays and channel groups. CellProfiler is included as an established baseline on the assay it was built for, and the difference between the two on the fixed-cell assay indicates how much a better-matched extractor might add to the live-cell assays.

### 3.2 Classification Accuracy Across Conditions

Cross-validated, DMSO-gated MoA-classification accuracy for every combination of assay, acquisition setting, channel group and feature extractor is given in Table 3. Accuracy ranges from 47.5 % to 77.7 %, and the ordering of conditions is broadly consistent between the two cell lines even though the absolute values are lower throughout in U2OS.

**Table 3.** DMSO-gated MoA classification cross-validated accuracy (%) for A549 and U2OS cells across all assays, acquisition settings, channel groups and feature extractors. The aggregation dimension states how the nine samples of a well at *N* = 9 were collected: spatially, as nine imaging sites, for fixed-cell Cell Painting, and temporally, as nine timepoints spanning 40–56 h, for the live-cell assays. LFI = label-free imaging: brightfield for fixed-cell Cell Painting and phase contrast for the live-cell assays. Combined = LFI together with the fluorescence channels. A cross marks a combination that does not exist: Cell Painting is a single 48 h endpoint and so has no LCTP, and CellProfiler is defined only for the fixed-cell fluorescence channels. Colour scales accuracy within each cell line; bold marks the best value per column within a cell line.

| **Assay** | **Aggregation Dimension** | DINOv3 |  |  |  |  |  |  |  |  | CellProfiler |  |
|  |  | LFI |  |  | Flr |  |  | Combined |  |  | Flr |  |
|  |  | N=1 | N=9 | LCTP | N=1 | N=9 | LCTP | N=1 | N=9 | LCTP | N=1 | N=9 |
|---|---|---|---|---|---|---|---|---|---|---|---|---|
| **A549** |  |  |  |  |  |  |  |  |  |  |  |  |
| Cell Painting | Spatial | 55.1 | 65.8 | × | 62.2 | 67.4 | × | 61.0 | 68.7 | × | **69.3** | **77.7** |
| ChromaLIVE | Time | **60.3** | **68.9** | 65.9 | **64.1** | **71.8** | **66.9** | **68.1** | **74.4** | **73.8** | × | × |
| Live Cell Painting | Time | 57.5 | 61.5 | **66.0** | 57.4 | 63.4 | 63.8 | 65.3 | 66.5 | 70.5 | × | × |
| **U2OS** |  |  |  |  |  |  |  |  |  |  |  |  |
| Cell Painting | Spatial | 48.0 | 66.8 | × | 60.7 | **71.4** | × | 60.7 | **71.0** | × | **67.4** | **73.7** |
| ChromaLIVE | Time | **56.4** | **70.2** | **70.3** | **61.5** | 62.7 | **63.9** | **62.8** | 69.4 | **71.3** | × | × |
| Live Cell Painting | Time | 47.5 | 58.2 | 63.2 | 51.5 | 58.6 | 56.3 | 56.9 | 62.5 | 62.7 | × | × |

The weakest conditions in the study are single-sample acquisitions using one modality. Fixed-cell Cell Painting at *N* = 1 with label-free features alone reaches 55.1 % in A549 and 48.0 % in U2OS, and live-cell Cell Painting at *N* = 1 reaches 57.5 % and 47.5 %. Increasing the number of samples contributing to a well profile raises accuracy in every assay and channel group. For the fixed-cell assay the gain from nine imaging sites is large: label-free accuracy rises from 55.1 % to 65.8 % in A549 and from 48.0 % to 66.8 % in U2OS. For the live-cell assays, N=9 (TA) produces gains of comparable size without any change to acquisition: ChromaLIVE Combined accuracy rises from 68.1 % to 74.4 % in A549 and from 62.8 % to 69.4 % in U2OS.

Combining label-free and fluorescence features is at least as good as either modality alone in 12 of the 16 DINOv3 conditions, but what each modality contributes differs between the fixed- and live-cell assays. In the fixed-cell assay, Combined and Flr are close throughout: 68.7 % against 67.4 % in A549 and 71.0 % against 71.4 % in U2OS at *N* = 9, so brightfield adds little on top of the five fluorescence channels. In the live-cell assays each modality adds to the other. For ChromaLIVE at *N* = 9 in A549, Combined reaches 74.4 % against 68.9 % for LFI and 71.8 % for Flr; for live-cell Cell Painting in U2OS, Combined reaches 62.5 % against 58.2 % and 58.6 %. Across the live-cell conditions Combined exceeds both single-modality values in ten of twelve cases, whereas in the fixed-cell assay the gain over Flr alone is absent.

Absolute accuracy also differs between the three assays. Among DINOv3 configurations, the highest accuracy in A549 is 74.4% (ChromaLIVE, Combined, N=9) and in U2OS 71.4% (fixed-cell assay, Flr, N=9).The highest accuracy anywhere in the study is the fixed-cell assay analysed with CellProfiler, at 77.7 % in A549 and 73.7 % in U2OS.

Per-class accuracy spans a wide range, by design: the panel was chosen to include mechanisms with strong, well-characterised cytological phenotypes as well as mechanisms that are harder to resolve morphologically. TUB and HDAC inhibitors are classified near ceiling in both cell lines, PARP inhibitors lowest, and the AKT, CDK and MAPK classes fall between. Design choices change the outcome most in the intermediate classes. Per-MoA and per-compound breakdowns are given in Supplementary Section S2.

### 3.3 Which Design Factors Have a Consistent Effect

The patterns described above were tested by pairing configurations that differ only in the factor of interest and comparing their accuracies with a paired Wilcoxon signed-rank test (Section 2.12; Table 4).

**Table 4.** Paired statistical comparisons of factors affecting DMSO-gated MoA classification accuracy.

| Factor | Comparison | *n* | Mean<sub>*A*</sub> (%) | Mean<sub>*B*</sub> (%) | Cohen's *d* | *p*-value |
|---|---|---|---|---|---|---|
| Cell Line | A549 vs U2OS | 26 | 65.9 | 62.5 | +0.88 | **<0.001** |
| Sampling depth | N=9 vs N=1 | 20 | 67.5 | 59.7 | +1.95 | **<0.001** |
| Temporal Integration | LCTP vs N=1 | 12 | 66.2 | 59.1 | +1.76 | **<0.001** |
|  | LCTP vs N=9 | 12 | 66.2 | 65.7 | +0.18 | 0.519 |
| Channel Group | Flr vs LFI | 16 | 62.7 | 61.3 | +0.26 | 0.298 |
|  | Combined vs LFI | 16 | 66.6 | 61.3 | +1.48 | **<0.001** |
|  | Combined vs Flr | 16 | 66.6 | 62.7 | +1.29 | **<0.001** |

Sampling depth had the largest effect of any factor examined. Profiles built from nine samples of a well exceeded profiles built from a single sample by 7.8 percentage points (67.5 % against 59.7 %; *d* = +1.95, *p <* 0.001, *n* = 20). This comparison pools two routes to the same end: nine imaging sites in the fixed-cell assay, and TA over nine timepoints in the live-cell assays. Treating them together is justified by their acting in the same direction and with similar magnitude in every assay, and it states the practical point directly: what matters is how many cells contribute to a well profile, not whether they were collected across space or across time. In Supplementary Table S9, we show that the main gain in accuracy comes from pooling more samples during testing and that training on stable (N=9) profiles but then testing on noisier profiles (N=1) is the worst combination.

Temporal profiling improved on single-timepoint analysis but not on the deeper sampling regime. LCTP exceeded *N* = 1 by 7.1 points (66.2 % against 59.1 %; *d* = +1.76, *p <* 0.001, *n* = 12) and was indistinguishable from *N* = 9 (66.2 % against 65.7 %; *d* = +0.18, *p* = 0.519). On average, therefore, trajectory information and additional population sampling are interchangeable routes to the same accuracy. That average conceals a compound-level divergence in both directions, which is the subject of Section 3.5.

The Combined channel group exceeded label-free imaging alone (66.6 % against 61.3 %; *d* = +1.48, *p <* 0.001) and fluorescence alone (66.6 % against 62.7 %; *d* = +1.29, *p <* 0.001), both with *n* = 16, whereas the two modalities did not differ from one another (fluorescence 62.7 % against label-free 61.3 %; *d* = +0.26, *p* = 0.298). Neither modality is systematically the better one, and the value of each is best expressed as what it adds to the other, which differs by assay as described in Section 3.2.

Cell line was a consistent but intermediate factor: A549 was classified more accurately than U2OS across matched conditions (65.9 % against 62.5 %; *d* = +0.88, *p <* 0.001, *n* = 26). The difference between the lines is most apparent per compound, consistent with compound efficacy and phenotypic response varying with the cellular context.

### 3.4 Where Label-Free and Fluorescence Disagree

The aggregate result that label-free and fluorescence features perform equally well on average does not imply that they succeed on the same compounds. Comparing the two channel groups compound by compound, at matched *N* = 9 with DINOv3 features, shows that agreement is only moderate (Fig. 2). Compounds lie well off the identity line in both directions in every assay and both cell lines, and the scatter is wider for the live-cell assays than for the fixed-cell assay.

**Fig. 2.**
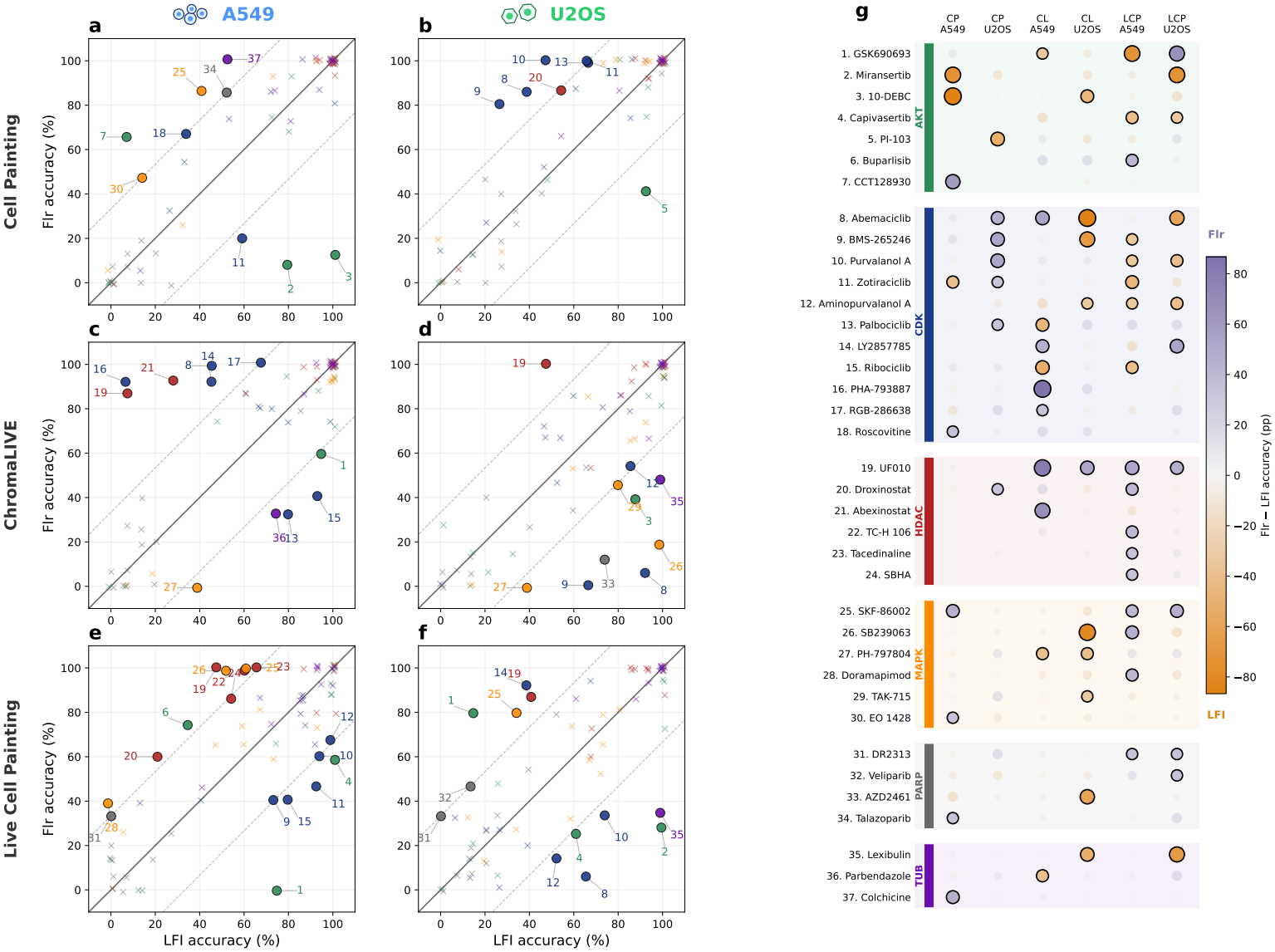
Per-compound accuracy from label-free and fluorescence features. **a-f**, DMSO-gated accuracy per compound from fluorescence (Flr) features against label-free (LFI) features, with DINOv3 features at *N* = 9, for fixed-cell Cell Painting (**a, b**), ChromaLIVE (**c, d**) and live-cell Cell Painting (**e, f** ) in A549 (left) and U2OS (right). Each point is one compound, coloured by MoA; its accuracy is the percentage of its 15 wells (five on each of three plates) assigned to the annotated MoA. The solid line marks identity and the dashed lines a difference of ±33.3 percentage points, that is, five of 15 wells; compounds on or outside the dashed lines are outlined and numbered. **g**, Flr minus LFI accuracy for every numbered compound (rows, grouped by MoA) in each of panels **a**-**f** (columns). Colour and dot size encode the signed difference; outlined dots mark differences of at least 33.3 percentage points.

One compound shows the pattern particularly clearly. Lexibulin in U2OS is classified correctly from label-free features in both live-cell assays (100 % at N = 9) but largely fails from their fluorescence features (33.3 % under live-cell Cell Painting and 46.7 % under ChromaLIVE), and adding fluorescence to the label-free set lowers the Combined accuracy to 26.7 % and 53.3 % respectively. In the fixed-cell assay the compound reaches 100 % with every channel group, and in A549 both modalities classify it well, so the failure is specific to live-cell fluorescence in one cell line rather than a property of the compound. Because it is among the clearest cases in which adding fluorescence degrades a correct label-free call, it is examined directly in Section 3.5.

### 3.5 Compound-Level Cases

Three compounds illustrate, at the level of individual images, the mechanisms underlying the aggregate results above (Fig. 3). Each was selected from a pattern already visible in the preceding sections rather than by inspection of the images: OSU-03012 from the divergence between trajectory and endpoint analysis, Lexibulin from the modality discrepancy in Section 3.4, and the PARP pair from PARP being the lowest-scoring class in Section 3.2.

**Fig. 3.**
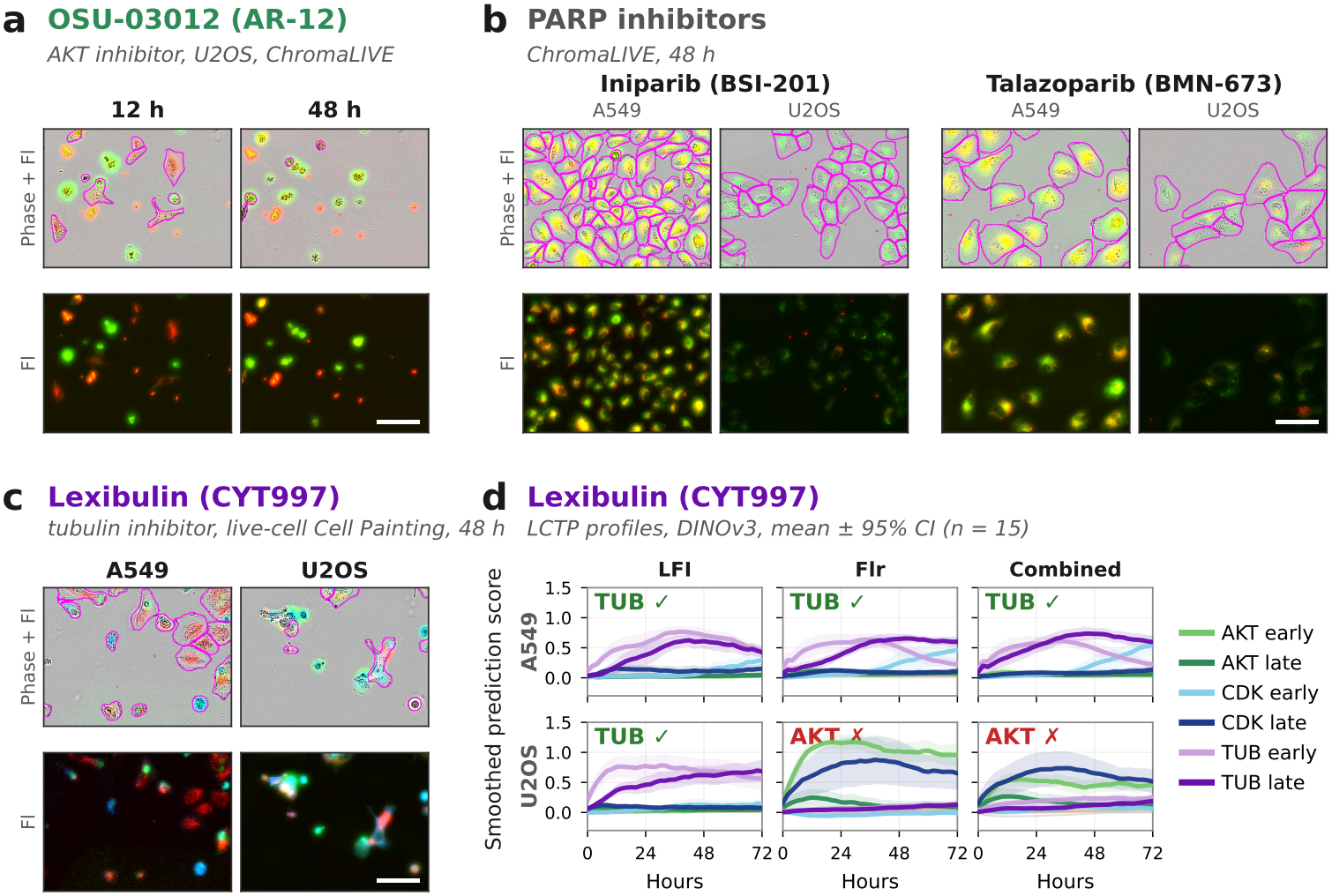
Compound-level case studies. **a**, OSU-03012 (AKT inhibitor) in U2OS under ChromaLIVE at 12 h and 48 h. **b**, The PARP inhibitors iniparib and talazoparib in A549 and U2OS under ChromaLIVE at 48 h. **c**, Lexibulin (tubulin inhibitor) in A549 and U2OS under live-cell Cell Painting at 48 h. In **a**-**c** the upper row overlays phase contrast, fluorescence and the label-free segmentation masks, and the lower row shows fluorescence only; each tile is one quarter of a field of view, and the scale bar is 100 µm. **d**, LCTP prediction-score profiles of Lexibulin under live-cell Cell Painting in A549 (top) and U2OS (bottom) from LFI, Flr and Combined features (columns). Each line is the smoothed score of one MoA from the early or late model; AKT, CDK and TUB are highlighted and the remaining MoAs drawn faintly. Lines and shaded bands show the mean and 95 % confidence interval over the compound’s 15 wells. The label in each panel gives the majority call and whether it is correct.

#### Cytotoxicity depletes the endpoint population (OSU-03012)

The AKT inhibitor OSU-03012 was classified far more accurately from the live-cell trajectory than at a single endpoint, see Supplementary Data 1 for all accuracies. The compound reduced viability to approximately 30 % in A549 and 10-20 % in U2OS by 48 h, depleting the population available for fixation and staining at the endpoint, see Supplementary Figure S1. Per-compound accuracy is 0.0 % in the fixed-cell assay in both cell lines and with both feature extractors. Early frames of the live trajectory capture cells with compound-altered morphology that have not yet died (Fig. 3a), and the MoA call is recovered from these. With label-free features, LCTP reaches 73.3 % in A549 under live-cell Cell Painting and 73.3 % in U2OS under ChromaLIVE, against 38.5 % and 0.0 % respectively for the same assays at a single timepoint where only 13 and 11 of the 15 wells retained live cells. OSU-03012 is therefore not intrinsically difficult to resolve morphologically; it is difficult to resolve at a single late endpoint, because by then the informative phenotype has collapsed into cell death.

#### Accuracy is bounded by annotation quality (Iniparib)

Iniparib, annotated here as a PARP inhibitor, was classified at 53.3 % in A549 and 6.7 % in U2OS under nine-site fixed-cell acquisition with CellProfiler features, and at 6.7 % and 13.3 % under ChromaLIVE with Combined DINOv3 features at *N* = 9. The ChromaLIVE images agree with the accuracy: treated cells display morphology and fluorescence staining patterns close to vehicle, with no evident perturbation (Fig. 3b). Talazoparib, profiled under identical conditions, reaches 93.3 % and 73.3 % respectively in the fixed-cell assay and 86.7 % and 100 % under ChromaLIVE, and presents the phenotype expected of PARP inhibition, with retained viability together with cell enlargement and a broader distribution of fluorescence through the cell body. Iniparib was introduced as a PARP inhibitor in 2008 [33, 34], but was subsequently shown to have low PARP binding affinity *in vitro* [35, 36] and failed in clinical trials [37]. Its low classification accuracy is therefore consistent with the compound producing no PARP-inhibitor phenotype, because it does not act as one. For this compound the profiling result is not a failure of the assay but agreement with the pharmacology, and it indicates that per-compound accuracy in a benchmark of this kind is bounded in part by the quality of the mechanism annotations against which it is scored.

#### A misclassification can be informative (Lexibulin)

In live-cell A549 the tubulin-targeting compound Lexibulin was called correctly from label-free features, from fluorescence features, and from their combination. In U2OS, label-free features again supported a robust TUB call at both early and late time-points, but under live-cell Cell Painting the fluorescence features instead produced a confident non-TUB call (split as 8/15 AKT and 7/15 CDK), and adding them to the label-free set degraded the combined prediction to 26.7 % at *N* = 9 (Fig. 3c). The Eq. profiles show this directly (Fig. 3d): the TUB score dominates throughout the trajectory for label-free features, whereas for fluorescence features a competing score rises above it. Lexibulin has documented secondary activities alongside its primary effect on tubulin, including cell-cycle arrest and inhibition of AKT signalling [38, 39], and, in osteosarcoma cells specifically, elevated mitochondrial ROS and endoplasmic reticulum stress [40, 41]. Consistent with this, the fluorescence readouts diverge in U2OS: intensities in channels 2 (Incucyte® MMP) and 3 (CellMask Actin) are markedly higher for Lexibulin-treated cells than for other TUB compounds. The two channel groups thus report different layers of the compound’s activity, label-free imaging the primary tubulin phenotype and fluorescence the secondary stress and signalling response, and scoring against a single annotated class counts the second as an error. Classification accuracy measures agreement with an assigned label rather than the quantity of biological information recovered, and for compounds acting on more than one target the two diverge.

## 4 Discussion

Across three matched imaging workflows, the number of samples pooled into each well profile affected MoA-classification accuracy more than any other factor we tested, followed by combining label-free and fluorescence features, and then by cell line. Whether the additional samples came from more imaging sites or more time points made little difference.

Deeper sampling improved accuracy in all 20 matched configurations. A well profile is an estimate of the population response, and the fewer cells it rests on, the noisier it is. Most of the benefit came from pooling the profile during testing, and not during model training (Supplementary Section S3.3; Supplementary Table S9). During training, a model sees many noisy profiles per class and can average across them; a prediction rests on a single profile, so its noise passes straight into the call. A model trained at *N* = 9 has also learned a tighter class structure than a single *N* = 1 profile can match, and when applied to *N* = 1 profiles it performed worse than a model trained at *N* = 1 in every configuration (Supplementary Table S9). Evaluations that build training and test profiles the same way never expose this, but it matters whenever a model is reused on data acquired differently, for example a reference model built on nine-site data and applied to a screen imaged at fewer sites.

Nine sites per well is already the Cell Painting standard [5], so the point is not to introduce it but to not give it up lightly. Imaging fewer sites is an obvious way to save acquisition time and storage, and our results show what that saving costs. Live-cell imaging has no such choice: keeping a short imaging cycle across a 384-well plate restricts it to one or two sites per well. Pooling nine timepoints recovered a benefit similar to pooling nine sites (Table 3), even though timepoints largely re-observe the same cells while sites add new ones. When the goal is a deeper profile, time can stand in for space.

TA, introduced here, deliberately collapses time: it turns a single-site time series into a profile comparable to a nine-site endpoint. It requires no change to acquisition, can be applied retrospectively to any recorded time series, at any timepoint of interest, and produces an ordinary well profile, so it serves clustering, similarity search or any other downstream analysis as well as classification. The previously introduced LCTP method instead keeps the time dimension. It classified as accurately as TA on average and also shows when a response starts and whether it persists. Because it trains models on specific time windows, however, LCTP is tied to classification and its interpretation, whereas TA yields a more stable profile that any downstream analysis can use. Per compound, the two methods diverged in both directions (Supplementary Figure S7): they reached similar overall accuracy but succeeded on different compounds.

The results for compound OSU-03012 show when the trajectory matters. Although we chose its concentration to avoid overt toxicity, it had killed most cells by 48 h, and the fixed-cell endpoint classified none of its wells correctly. The early live-cell frames still showed treated cells before they died, and LCTP recovered the AKT call from these (Section 3.5). Large screens usually test each compound at a single concentration, and that concentration will be too high for some of them. An endpoint assay loses the mechanism of those compounds; a time series reads it from the response that precedes cell death. Because the live-cell assays classify cells as live or dead from phase contrast, the same data also show when a compound turns toxic, and therefore which timepoints still carry its phenotype.

Beyond sampling depth and time, the choice of imaging channels also affected accuracy. Combining label-free and fluorescence features outperformed either alone, while neither modality was better on its own (Section 3.3). The gain came from the live-cell assays; in the fixed-cell assay, five fluorescence channels already captured what brightfield added. A label-free channel is therefore most valuable when the fluorescence panel is small, as it usually is in live-cell imaging, and it comes at no extra labelling cost.

Lexibulin shows the two modalities reporting different biology. In U2OS under live-cell Cell Painting, label-free features called it a tubulin inhibitor throughout the time course, while fluorescence features called it an AKT inhibitor and the combined features a split between AKT (8 of 15 wells) and CDK (7 of 15 wells) inhibitor (Fig. 3d). Besides depolymerising tubulin, Lexibulin suppresses PI3K/AKT signalling [38, 39] and causes G2/M cell-cycle arrest [39], and in osteosarcoma cells it induces ER stress and ROS, with mitochondria contributing to the ROS [41]. The fluorescence signal came from the mitochondrial and actin channels, and the divergence appeared in U2OS, an osteosarcoma line, but not in A549. Accuracy scored these calls as errors, yet each is consistent with a documented activity of the compound. A compound on which the two modalities confidently disagree is therefore a candidate multi-target compound, which can be tested on any dataset with two channel groups and polypharmacology annotations. Iniparib makes the same point from the other side: it is annotated as a PARP inhibitor, does not inhibit PARP [35, 36], and looked like vehicle in our images (Fig. 3b). The assay agreed with the pharmacology and was scored wrong.

The ChromaLIVE method for live-cell imaging has two channels without defined organelle targets [11], and live-cell Cell Painting three channels for mitochondria, endoplasmic reticulum and actin. Yet adding either panel to label-free features raised accuracy by a similar amount (Section 3.2). We ran both assays at the same site, on the same instrument, with the same protocol, plate layout and segmentation; only the dyes differed. The higher absolute accuracy of ChromaLIVE was already present in the label-free features and so does not come from the dyes. Sivagurunathan et al. [12] likewise found that substituting individual Cell Painting dyes had minimal impact on profiling performance, and that ChromaLIVE differed from the standard panel mainly in which compound classes it resolved. The dye panel is therefore a design choice rather than a fixed part of the method: low-toxicity, low-cost dyes suit classification screens, and targeted dyes remain the choice when a readout from a named compartment is needed, as Lexibulin’s mitochondrial signal illustrates.

The assays used in this study differ in number of channels, stains and label-free modality. To achieve comparable data in the feature extraction step, we used a general-purpose feature extractor, DINOv3 [15], applied identically to every assay. The alternative, tuning a feature extraction model to these specific datasets as a group or individually, introduces yet another variable, with results dependent on the model tuning. DINOv3 is pretrained on natural images, and on fixed Cell Painting the purpose-built CellProfiler [8, 9] outperformed it, although the two also differ in segmentation. We therefore expect assay-specific or microscopy-trained features to raise the accuracies reported here, including for the live-cell assays, where no purpose-built pipeline exists. Assay format is also tied to lab-site, instrument and segmentation, so we treat absolute differences between assays as reference points; the depth, modality and cell-line comparisons each hold the assay fixed.

As metric for comparisons we used MoA classification accuracy because it measures performance quantitatively against reference compounds; judging which approach is best from unsupervised profiles is more subjective, especially without reference compounds. Accuracy measures agreement with an annotated label, however, so a compound that acts on several targets, such as Lexibulin, or not on its annotated one, such as Iniparib, can be profiled in a biologically correct way and still score as an error. Low per-compound accuracy should therefore be checked against the compound’s pharmacology, and against viability and kinetics where these are available, before it is read as a failure of the assay.

The study covers two cell lines, six mechanism classes and one concentration per compound. Accuracy depended on both cell line and class, so rankings may shift in other cell lines, and mechanisms outside this panel may need further optimisation. Additional cell lines, a broader mechanism panel and more concentrations will show how far these findings generalise.

In conventional fixed-cell Cell Painting, imaging nine sites per well is standard practice, and our results support this approach: increased sampling depth consistently improved classification accuracy. Live-cell painting, in contrast, is generally restricted to one or two sites per well and is often analysed at a single timepoint. TA addresses this constraint by pooling repeated observations from the same site across time, thereby increasing profile depth without requiring additional imaging sites. Because the aggregation window can be centred on any timepoint, a single live-cell recording can yield deeper phenotypic profiles at the time most likely to capture a treatment response. Fixed-cell experiments require this endpoint to be chosen in advance, whereas TA permits informative timepoints to be selected retrospectively. When temporal trajectories themselves are biologically informative, LCTP offers a complementary approach.

A label-free channel can be incorporated into either format without additional labelling cost. It is likely to be most valuable when the fluorescence panel is limited, for example in live-cell imaging or in reduced-channel assays intended to reduce cost or toxicity. In our study, however, it added little when used alongside five fluorescence channels. Fixed-cell Cell Painting can accommodate richer fluorescence panels, enabling more detailed, compartment-specific measurements.

While conventional fixed-cell Cell Painting remains the more established profiling modality, live-cell painting should be viewed as an evolving and promising complementary modality. TA demonstrates one route to compensate for limited spatial sampling by making use of repeated measurements that are already collected during live-cell experiments. Our earlier work on LCTP [24] further shows the potential of directly exploiting response dynamics over time. Together, TA and LCTP point to complementary paths for developing live-cell painting into a more flexible and information-rich approach to phenotypic profiling.

## 5 Conclusions

In this study, we assembled three matched cross-platform datasets: a fixed-cell Cell Painting dataset and two live-cell profiling datasets using distinct dye sets. All datasets used a common compound library across two cell lines, with aligned experimental conditions and replicate structures. The assay workflows differed in staining, instrumentation, and image-acquisition strategy. This matched design enabled a systematic comparison of experimental and analytical factors affecting mechanism-of-action (MoA) classification across the evaluated workflows. We found that greater sampling depth improved classification accuracy, primarily by producing more robust and less noisy morphological profiles for prediction rather than by substantially improving the model itself. We also found that combining features extracted from label-free imaging with fluorescence imaging outperformed either modality alone, which that has not been shown before. For live-cell profiling, we introduce TA, aggregation across neighbouring time points as a practical strategy to increase effective sampling depth. By leveraging temporal information, this approach can compensate for limited spatial sampling in live-cell imaging and achieve robust MoA classification. In our evaluation, temporal aggregation achieved MoA-classification accuracy comparable to temporal profiling. Whereas temporal aggregation is designed primarily for classification, temporal profiling additionally enables interpretation of response timing, duration, and transient behaviour. Although evaluated for MoA classification, these findings may extend to other cell-profiling assays that use machine learning on aggregated single-cell profiles. In such settings, improving the robustness of input profiles through deeper sampling may similarly be more important than changes to the predictive model itself. By making these datasets publicly available, we aim to provide a resource for developing and benchmarking methods in morphological profiling.

## Abbreviations

Brtf: brightfield
LFI: label-free imaging
DMSO: dimethyl sulfoxide (vehicle control)
MoA: mechanism of action
Eq.: equivalence (score)
*N*: sampling depth: imaging sites or timepoints pooled per well profile
Flr: fluorescence (channel group)
Ph: phase contrast
LCTP: Live Cell Temporal Profiling
TA: temporal aggregation

## Data availability

The image data, single-cell features and well-level profiles generated in this study are available from the corresponding authors upon request during peer review and will be made publicly available upon publication. Per-compound classification accuracies for every analysed configuration are provided as Supplementary Data 1.

## Code availability

The code used for feature extraction, profile construction, temporal aggregation, MoA classification and Live Cell Temporal Profiling is available from the corresponding authors upon request during peer review and will be made publicly available upon publication.

## Supplementary information

The Supplementary Information (Supplementary Sections S1–S5, Supplementary Figures S1–S7 and Supplementary Tables S1–S13), Supplementary Data 1 (per-compound accuracies for every configuration) and Supplementary Data 2 (compound panel with final well concentrations) accompany this paper.

## Acknowledgements

The authors acknowledge the support from the Chemical Biology Consortium Sweden (CBCS), Uppsala University and Karolinska Institutet; a national research infrastructure funded by the Swedish Research Council (dr.nr.2021-00179) and SciLifeLab.

## Author contributions

Contributions are listed according to the CRediT taxonomy. **Conceptualization:** E.F., D.H., J.T., P.J., G.L., O.S. **Data curation:** E.F., D.H., J.R., J.J., G.L. **Formal analysis:** E.F., D.H., P.J. **Funding acquisition:** J.T., O.S. **Investigation:** E.F., D.H., J.R., P.J., G.L., O.S. **Methodology:** E.F., P.J., G.L. **Project administration:** E.F. **Resources:** E.F., D.H., J.C.-P., J.T., G.L., O.S. **Software:** E.F., D.H., J.J., P.J. **Supervision:** B.M., J.C.-P., J.T., P.J., G.L., O.S. **Validation:** E.F., D.H., J.R., J.J., P.J., G.L. **Visualization:** E.F., P.J. **Writing - original draft:** E.F., D.H., P.J., G.L., O.S. **Writing - review & editing:** E.F., D.H., J.R., J.J., B.M., J.C.-P., J.T., P.J., G.L., O.S.

## Use of generative AI and AI-assisted technologies in the writing process

During the preparation of this work the author(s) used large-language models (LLMs) including Chat-GPT and Claude in order to improve readability and grammar. After using this tool/service, the author(s) reviewed and edited the content as needed and take(s) full responsibility for the content of the published article.

## References

[1] Tang, Q. et al. Morphological profiling for drug discovery in the era of deep learning. Briefings in Bioinformatics 25, bbae284 (2024).

[2] Schneidewind, T. et al. Morphological profiling identifies a common mode of action for small molecules with different targets. ChemBioChem 21, 3197–3207 (2020).

[3] Gustafsdottir, S. M. et al. Multiplex cytological profiling assay to measure diverse cellular states. PLOS ONE 8, e80999 (2013).

[4] Cimini, B. A. et al. Optimizing the Cell Painting assay for image-based profiling. Nat Protoc 18, 1981–2013 (2023). URL 10.1038/s41596-023-00840-9.

[5] Bray, M.-A. et al. Cell Painting, a high-content image-based assay for morphological profiling using multiplexed fluorescent dyes. Nature Protocols 11, 1757–1774 (2016).

[6] Seal, S. et al. Cell Painting: a decade of discovery and innovation in cellular imaging. Nature Methods 22, 254–268 (2025).

[7] Pahl, A. & Sievers, S. in The Cell Painting assay as a screening tool for the discovery of bioactivities in new chemical matter (eds Ziegler, S. & Waldmann, H.) Systems Chemical Biology: Methods and Protocols, Vol. 1888 of Methods in Molecular Biology 115–126 (Humana Press, New York, NY, 2019).

[8] Carpenter, A. E. et al. CellProfiler: image analysis software for identifying and quantifying cell phenotypes. Genome Biology 7, R100 (2006).

[9] Stirling, D. R. et al. CellProfiler 4: improvements in speed, utility and usability. BMC Bioinformatics 22, 433 (2021).

[10] Shroff, H., Testa, I., Jug, F. & Manley, S. Live-cell imaging powered by computation. Nature Reviews Molecular Cell Biology 25, 443–463 (2024).

[11] Cottet, M. et al. Live cell painting: New nontoxic dye to probe cell physiology in high content screening. SLAS Discovery 29, 100121 (2024).

[12] Sivagurunathan, S. et al. Alternate dyes for image-based profiling assays. SLAS Discovery 36, 100268 (2025).

[13] Harrison, P. J. et al. Evaluating the utility of brightfield image data for mechanism of action prediction. PLOS Computational Biology 19, e1011323 (2023).

[14] Oquab, M. et al. DINOv2: Learning robust visual features without supervision. arXiv preprint 2304.07193 (2023).

[15] Siméoni, O. et al. DINOv3. arXiv preprint 2508.10104 (2025).

[16] Doron, M. et al. Unbiased single-cell morphology with self-supervised vision transformers. bioRxiv (2023).

[17] Kim, V. et al. Self-supervision advances morphological profiling by unlocking powerful image representations. Scientific Reports 15, 4876 (2025).

[18] Morelli, F. M., Kim, V., Hecker, F., Geibel, S. & Marín Zapata, P. A. uni-DINO: Assay-independent feature extraction for fluorescence microscopy images. Computational and Structural Biotechnology Journal 27, 928–936 (2025).

[19] Isaev, D. Y. et al. A self-supervised machine learning pipeline for extracting information from live cell images at multiple doses and timepoints. Scientific Reports 16, 891 (2026).

[20] dela Cruz-Chuh, J. et al. AI-based analysis of label-free live cell imaging of T-cell mediated tumor killing assay enables competitive and robust hit calling. SLAS Discovery 39, 100297 (2026).

[21] Caicedo, J. C. et al. Data-analysis strategies for image-based cell profiling. Nature Methods 14, 849–863 (2017).

[22] Serrano, E. et al. Reproducible image-based profiling with Pycytominer. Nature Methods 22, 677–680 (2025).

[23] Frey, B. M. et al. Single-cell morphological profiling reveals insights into programmed cell death. Artificial Intelligence in the Life Sciences 10, 100181 (2026).

[24] Forsgren, E. et al. The time dimension matters: Improving mode of action classification with live-cell imaging. Artificial Intelligence in the Life Sciences 9, 100152 (2026).

[25] Arevalo, J. et al. Evaluating batch correction methods for image-based cell profiling. Nature Communications 15, 6516 (2024).

[26] Francisco Rodríguez, M. A., Carreras Puigvert, J. & Spjuth, O. Designing microplate layouts using artificial intelligence. Artificial Intelligence in the Life Sciences 3, 100073 (2023).

[27] Edlund, C. et al. LIVECell: a large-scale dataset for label-free live cell segmentation. Nature Methods 18, 1038–1045 (2021).

[28] Sartorius. Incucyte® AI cell health analysis software module. https://www.sartorius.com/en/products/live-cell-imaging-analysis/live-cell-analysis-software/incucyte-ai-cell-health-analysis-software-module (2025). Accessed 10 March 2025.

[29] Lovell, G. et al. Abstract 5418: AI-driven image analysis enables simplified, label-free cytotoxicity screening. Cancer Research 83, 5418 (2023).

[30] Pachitariu, M., Rariden, M. & Stringer, C. Cellpose-SAM: superhuman generalization for cellular segmentation. bioRxiv (2025).

[31] Stringer, C., Wang, T., Michaelos, M. & Pachitariu, M. Cellpose: a generalist algorithm for cellular segmentation. Nature Methods 18, 100–106 (2021).

[32] Forsgren, E., Cloarec, O., Jonsson, P., Lovell, G. & Trygg, J. A scalable, data analytics workflow for image-based morphological profiles. Chemometrics and Intelligent Laboratory Systems 254, 105232 (2024).

[33] Kopetz, S. et al. First in human phase I study of BSI-201, a small molecule inhibitor of poly ADP-ribose polymerase (PARP) in subjects with advanced solid tumors. Journal of Clinical Oncology 26, 3577 (2008).

[34] Vinayak, S. & Ford, J. M. PARP inhibitors for the treatment and prevention of breast cancer. Current Breast Cancer Reports 2, 190–197 (2010).

[35] Patel, A. G., De Lorenzo, S. B., Flatten, K. S., Poirier, G. G. & Kaufmann, S. H. Failure of iniparib to inhibit poly(ADP-ribose) polymerase in vitro. Clinical Cancer Research 18, 1655–1662 (2012).

[36] Liu, X. et al. Iniparib nonselectively modifies cysteine-containing proteins in tumor cells and is not a bona fide PARP inhibitor. Clinical Cancer Research 18, 510–523 (2012).

[37] Mateo, J., Ong, M., Tan, D. S. P., Gonzalez, M. A. & de Bono, J. S. Appraising iniparib, the PARP inhibitor that never was: what must we learn? Nature Reviews Clinical Oncology 10, 688–696 (2013).

[38] Teng, Y., Cai, Y., Pi, W., Gao, L. & Shay, C. Augmentation of the anticancer activity of CYT997 in human prostate cancer by inhibiting Src activity. Journal of Hematology & Oncology 10, 118 (2017).

[39] Chen, X. et al. The microtubule depolymerizing agent CYT997 effectively kills acute myeloid leukemia cells via activation of caspases and inhibition of PI3K/Akt/mTOR pathway proteins. Experimental and Therapeutic Medicine 6, 299–304 (2013).

[40] Zhu, P. et al. Mechanism and role of endoplasmic reticulum stress in osteosarcoma. Biomolecules 12, 1882 (2022).

[41] Wang, Z. et al. CYT997 (Lexibulin) induces apoptosis and autophagy through the activation of mutually reinforced ER stress and ROS in osteosarcoma. Journal of Experimental & Clinical Cancer Research 38, 44 (2019).

