## Supplementary material for "Sampling Depth Drives Mechanism-of-Action Classification Accuracy in a Controlled Cross-Platform Evaluation of Fixed- and Live-Cell Painting": supplementary.pdf

This document accompanies the main text. Supplementary sections, tables and figures are numbered with the prefix S; unprefixed numbers refer to the main text. Unless stated otherwise, accuracies are DMSO-gated cross-validated MoA classification accuracies computed from the same runs as main-text Table 3, with the abbreviations defined there: LFI is label-free imaging, Flr the fluorescence channels, Combined their concatenation, $N$ the number of samples pooled into a well profile, and LCTP the time-series analysis. Per-compound accuracies for every configuration are provided as Supplementary Data 1 (`supplementary_data_1_per_compound_accuracy.csv`). The compound panel with annotated MoA, compound identifier and final well concentration is provided as Supplementary Data 2 (`supplementary_data_2_compound_panel.csv`).

**S5 DMSO gate** **28**

### S1 Materials and acquisition

#### S1.1 Compound panel and reagents

The 71 compounds analysed are listed in Table S1 with their annotated MoA and the final well concentration; the same information is provided in machine-readable form as Supplementary Data 2.

Table S1: Compound panel. The 71 compounds analysed, grouped by annotated MoA, with the compound identifier and the final well concentration. Compound plates were dispensed once and used for all three assays.

| Compound | ID | Conc. (µM) |
| --- | --- | ---: |
| **AKT inhibitors (AKT), 12 compounds** | | |
| 10-DEBC hydrochloride | DUO003 | 13.3 |
| Afuresertib (GSK2110183) | S7521 | 13.3 |
| Buparlisib (BKM120) | S2247 | 1.7 |
| Capivasertib (AZD5363) | S8019 | 13.3 |
| CCT128930 | S2635 | 13.3 |
| GSK690693 | S1113 | 13.3 |
| Ipatasertib (GDC-0068) | S2808 | 13.3 |
| Miransertib (ARQ-092) | S6811 | 13.3 |
| OSU-03012 (AR-12) | S1106 | 13.3 |
| PI-103 | S1038 | 4.2 |
| Triciribine (NSC 154020) | S1117 | 13.3 |
| Uprosertib (GSK2141795) | S7492 | 4.2 |
| **CDK inhibitors (CDK), 12 compounds** | | |
| (R)-DRF053 dihydrochloride | DUO004 | 13.3 |
| Abemaciclib (LY2835219) | S5716 | 4.2 |
| Aminopurvalanol A | S0734 | 4.2 |
| BMS-265246 | S2014 | 13.3 |
| LY2857785 | S7511 | 4.2 |
| Palbociclib | S4482 | 4.2 |
| PHA-793887 | S1487 | 4.2 |
| Purvalanol A | S7793 | 4.2 |
| RGB-286638 free base | E2821 | 4.2 |
| Ribociclib (LEE011) | S7440 | 13.3 |
| Roscovitine (CYC202) | S1153 | 13.3 |
| Zotiraciclib | S7002 | 1.7 |
| **HDAC inhibitors (HDAC), 12 compounds** | | |
| Abexinostat (PCI-24781) | S1090 | 1.7 |
| Droxinostat | S1422 | 13.3 |
| M344 | S2779 | 1.7 |
| Pyroxamide | DUO006 | 4.2 |
| RG2833 (RGFP109) | S7292 | 13.3 |
| Ricolinostat (ACY-1215) | S8001 | 4.2 |
| Scriptaid | S8043 | 4.2 |
| Suberoyl bis-hydroxamic acid (SBHA) | DUO002 | 13.3 |
| Tacedinaline (CI994) | S2818 | 4.2 |
| TC-H 106 | S6738 | 13.3 |
| Tucidinostat (Chidamide) | S8567 | 4.2 |
| UF010 | S5810 | 13.3 |
| **MAP kinase inhibitors (MAPK), 11 compounds** | | |
| Binimetinib (MEK162) | S7007 | 4.2 |
| Cobimetinib (GDC-0973) | S8041 | 1.7 |
| Doramapimod (BIRB 796) | S1574 | 13.3 |
| EO 1428 | DUO005 | 13.3 |
| PH-797804 | S2726 | 13.3 |
| SB 242235 | S0387 | 13.3 |
| SB239063 | S7741 | 13.3 |
| SKF-86002 | E2630 | 13.3 |

*Continued from previous page*

| Compound | ID | Conc. (µM) |
| --- | --- | ---: |
| TAK-715 | S2928 | 13.3 |
| Trametinib (GSK1120212) | S2673 | 4.2 |
| Ulixertinib (BVD-523) | S7854 | 4.2 |
| **PARP inhibitors (PARP), 12 compounds** | | |
| (20S)-Protopanaxadiol | S4746 | 13.3 |
| AZD2461 | S7029 | 13.3 |
| DR2313 | S6977 | 13.3 |
| EB-47 dihydrochloride | DUO001 | 13.3 |
| Iniparib (BSI-201) | S1087 | 13.3 |
| IWR-1-endo | S7086 | 13.3 |
| ME0328 | S7438 | 13.3 |
| Niraparib (MK-4827) | S2741 | 4.2 |
| Rucaparib | S4948 | 4.2 |
| Stenoparib (E7449) | S8419 | 13.3 |
| Talazoparib (BMN 673) | S7048 | 4.2 |
| Veliparib (ABT-888) | S1004 | 13.3 |
| **Tubulin polymerisation inhibitors (TUB), 12 compounds** | | |
| Albendazole (SKF-62979) | S1640 | 4.2 |
| Colchicine (NSC 757) | S2284 | 13.3 |
| Fenbendazole | S2468 | 4.2 |
| Ixabepilone (BMS-247550) | S7930 | 4.2 |
| Lexibulin (CYT997) | S2195 | 13.3 |
| Mebendazole | S4610 | 1.7 |
| Nocodazole (R17934) | S2775 | 1.7 |
| Paclitaxel (NSC 125973) | S1150 | 4.2 |
| Parbendazole | S2444 | 4.2 |
| Vinblastine (NSC-49842) sulfate | S4505 | 1.7 |
| Vincristine (NSC-67574) sulfate | S1241 | 1.7 |
| Vinorelbine ditartrate (KW-2307) | S4269 | 1.7 |

Concentrations were selected per compound from internal cytotoxicity data (main-text Section 2.2); 36 compounds were used at 13.3 µM, 25 at 4.2 µM and 10 at 1.7 µM. Reagents and consumables are listed in Table S2.

Table S2: Reagent and consumable details. The same cell line stocks were used at both lab-sites: U2OS was shipped from Uppsala University to Sartorius and A549 from Sartorius to Uppsala University.

| **Product** | **Supplier** | **Cat. Number** | **Concentration** |
| --- | --- | --- | --- |
| *Shared between lab-sites* | | | |
| A549 cells (lung adenocarcinoma) | ATCC | CCL-185 | — |
| U2OS cells (osteosarcoma) | ATCC | HTB-96 | — |
| PhenoPlate™ 384-well plates | Revvity | 6057302 | — |
| *Sartorius* | | | |
| DMEM (U2OS-WT cells) | Gibco | 11965092 | — |
| F12K (A549-WT cells) | Gibco | 21127022 | — |
| FBS | Hyclone | SH30071.03 | 10% (v/v) |
| Penicillin–Streptomycin | Gibco | 15140-122 | 1% (v/v) |
| PBS | Gibco | 14190 | — |
| Trypsin-EDTA | Gibco | 25200 | — |
| ER-Tracker™ Green (BODIPY™ FL Glibenclamide) | Invitrogen | E34251 | 0.15% |
| Incucyte® MMP Reagent Kit | Sartorius | 4775 | 40 nM |
| CellMask™ Deep Red Actin Tracking Stain | Invitrogen | A57248 | 0.15% |
| Incucyte® OptiGreen | Sartorius | 6500-0045 | 0.5 mM |
| ChromaLIVE™ | Saguaro | — | 0.1% |
| *Uppsala University* | | | |
| DMEM (U2OS-WT cells) | Gibco | 31885-023 | — |
| F12K (A549-WT cells) | Gibco | 21127022 | — |
| FBS (heat-inactivated) | Gibco | 10500064 | 10% (v/v) |
| Penicillin–Streptomycin | Gibco | 15140-122 | 1% (v/v) |
| MycoAlert Mycoplasma kit | Lonza | LT07-218 | — |
| DPBS | Gibco | 14190250 | — |
| TrypLE Express | Gibco | A1217701 | — |
| T75 flasks | Thermo Scientific | 156499 | — |
| FluoroBrite™ DMEM | Gibco | A1896701 | — |
| MitoTracker™ Deep Red | Invitrogen | M22426 | 900 nM |
| Histofix | Histolab | 02176 | 2.4% (final) |
| Triton X-100 | Thermo Scientific | 85111 | 0.1% |
| Hoechst 33342 | Invitrogen | H3570 | 10 µg/mL |
| Wheat germ agglutinin, CF®568 conjugate | Biotium | 29077 | 15 µg/mL |
| Phalloidin, CF®568 conjugate | Biotium | 00044 | 5 µL/mL |
| SYTO™ 13 | Invitrogen | S7575 | 4 µM |
| Concanavalin A, CF®750 conjugate | Biotium | 29080 | 41 µg/mL |

The optical and detection configuration of the Squid microscope used for fixed-cell Cell Painting is given in Table S3.

Table S3: Optical and detection configuration of the Squid microscope used for fixed-cell Cell Painting. Excitation is provided by five LED lines plus a brightfield LED matrix; a single multi-band emission filter serves all fluorescence channels, so no emission filter wheel is required.

| Component | Specification |
| --- | --- |
| *Detection* | |
| Main imaging camera | Daheng Imaging MER2-1220-32U3M |
| Autofocus camera | Daheng Imaging MER2-630-60U3M |
| Autofocus source | 850 nm laser diode |
| Sampling | 0.333 µm per pixel |
| *Emission* | |
| Emission filter | Semrock BrightLine FF01-432/515/595/681/809-25 |
| Emission filter wheel | None (single multi-band filter) |
| *Excitation* | |
| 405 nm LED | slot 11 |
| 488 nm LED | slot 12 |
| 561 nm LED | slot 14 |
| 638 nm LED | slot 13 |
| 730 nm LED | slot 15 |
| Brightfield | LED matrix |

#### S1.2 Single-cell size relative to the crop window

Single cells were embedded from a fixed crop window centred on each cell, 224 px for the live-cell assays and 352 px for the fixed-cell assay (main-text Section 2.5). Table S4 summarises single-cell size relative to that window.

Table S4: Single-cell size relative to the crop window. Max-dim is the larger of the two bounding-box dimensions, in pixels, including the 5-pixel edge buffer on each side. Live-cell assays: all embedded crops (live and dead cells, all timepoints). Cell Painting: CellProfiler whole-cell bounding boxes. The window is 224 px for the live-cell assays and 352 px for the fixed-cell assay.

| Assay | Cell line | Cells | Median | p95 | p99 | Max | % > window |
| --- | --- | ---: | ---: | ---: | ---: | ---: | ---: |
| ChromaLIVE | A549 | 3,146,709 | 102 | 168 | 214 | 644 | 0.72 |
| ChromaLIVE | U2OS | 2,340,378 | 110 | 180 | 226 | 628 | 1.04 |
| Live Cell Painting | A549 | 3,618,929 | 102 | 168 | 212 | 656 | 0.64 |
| Live Cell Painting | U2OS | 2,068,795 | 104 | 200 | 270 | 656 | 2.65 |
| Cell Painting | A549 | 944,401 | 189 | 307 | 396 | 942 | 2.18 |
| Cell Painting | U2OS | 653,471 | 212 | 335 | 412 | 986 | 3.43 |

Cells larger than the window are centre-cropped rather than excluded. This affects between 0.6 and 3.4 % of cells in every assay and cell line.

#### S1.3 Viability and proliferation in the live-cell assays

The Incucyte cell-health readout classifies each segmented cell as live or dead, which gives viability and proliferation over the full time course without additional staining (Figure S1).

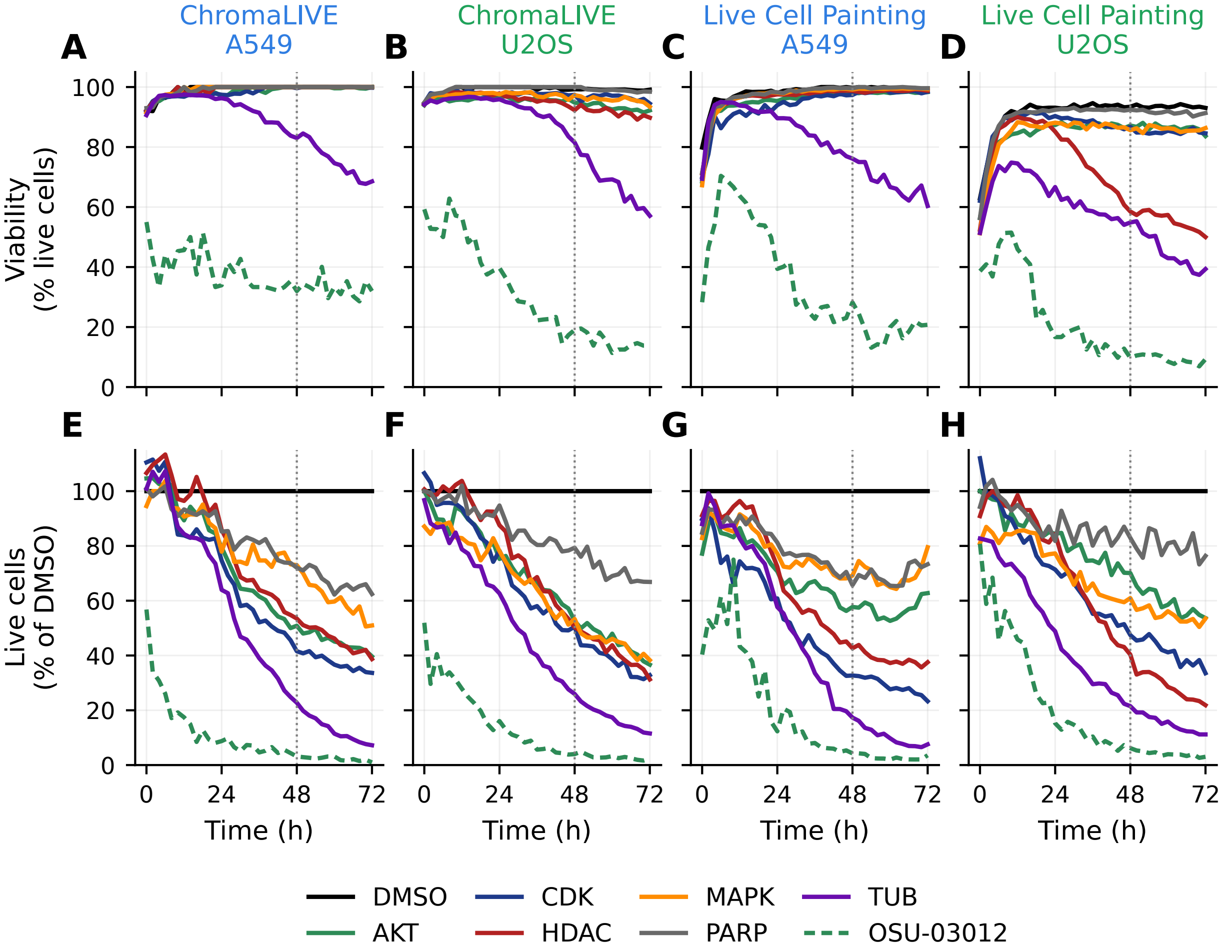

Figure S1: **Viability and proliferation over time in the live-cell assays.** (A–D) Viability, the percentage of segmented cells classified as live. (E–H) Number of live cells relative to the median of the DMSO wells on the same plate and timepoint. Lines are the median over the compounds of each MoA of the per-compound median over wells; black is DMSO and the dashed line OSU-03012. The dotted vertical line marks the 48 h fixed-cell endpoint.

At 48 h the AKT, CDK, MAPK and PARP classes remain above 85 % viability in every assay and cell line while slowing proliferation to different degrees, from 66–83 % of the DMSO live-cell count for PARP inhibitors to 33–51 % for CDK inhibitors. TUB inhibitors reduce both, to 55–83 % viability and 17–26 % of the DMSO count, and HDAC inhibitors reduce viability to 59 % in U2OS under live-cell Cell Painting only. OSU-03012, discussed in main-text Section 3.5, is the clearest exception: by 48 h viability has fallen to 32 % in A549 and 19 % in U2OS under ChromaLIVE, and to 28 % and 10 % under live-cell Cell Painting, and the number of live cells is 3–6 % of the DMSO wells on the same plate. The fixed-cell endpoint therefore samples a strongly depleted population for this compound.

### S2 Classification results in detail

#### S2.1 Accuracy per MoA

Tables S5 and S6 break the accuracies of main-text Table 3 down by MoA.

Table S5: Per-MoA classification accuracy (%) in A549 cells for every configuration of the main accuracy table. Each MoA value is the fraction of that class's held-out compound wells assigned to the correct MoA; wells falling below the DMSO gate count as errors. All is the overall accuracy reported in the main table. LFI = label-free imaging; Combined = LFI together with fluorescence. Colour scales accuracy from 0 to 100 %.

| Assay | Features | Setting | Channels | AKT | CDK | HDAC | MAPK | PARP | TUB | All |
|---|---|---|---|---|---|---|---|---|---|---|
| Cell Painting | DINOv3 | $N = 1$ | LFI | 56.1 | 64.4 | 72.2 | 43.0 | 7.2 | 86.7 | 55.1 |
| | | | Flr | 51.7 | 71.7 | 83.9 | 61.8 | 8.9 | 95.0 | 62.2 |
| | | | Combined | 50.0 | 75.6 | 83.9 | 57.0 | 5.0 | 94.4 | 61.0 |
| | | $N = 9$ | LFI | 68.3 | 64.4 | 90.6 | 68.5 | 11.7 | 91.7 | 65.8 |
| | | | Flr | 60.0 | 67.2 | 91.1 | 78.2 | 12.2 | 96.7 | 67.4 |
| | | | Combined | 65.0 | 66.1 | 90.6 | 80.0 | 13.9 | 97.8 | 68.7 |
| | CellProfiler | $N = 1$ | Flr | 70.9 | 76.8 | 88.8 | 68.9 | 26.1 | 87.7 | 69.3 |
| | | $N = 9$ | Flr | 80.0 | 81.7 | 91.7 | 75.2 | 42.2 | 95.6 | 77.7 |
| ChromaLIVE | DINOv3 | $N = 1$ | LFI | 68.0 | 49.4 | 71.7 | 70.9 | 10.0 | 92.8 | 60.3 |
| | | | Flr | 68.5 | 67.2 | 87.2 | 65.5 | 7.2 | 88.9 | 64.1 |
| | | | Combined | 77.0 | 71.7 | 90.0 | 71.5 | 8.3 | 90.6 | 68.1 |
| | | $N = 9$ | LFI | 77.1 | 65.6 | 80.6 | 78.8 | 16.1 | 96.1 | 68.9 |
| | | | Flr | 73.7 | 77.8 | 96.7 | 70.3 | 18.9 | 93.3 | 71.8 |
| | | | Combined | 82.1 | 77.8 | 97.8 | 72.7 | 21.1 | 95.0 | 74.4 |
| | | LCTP | LFI | 71.7 | 68.9 | 75.6 | 72.7 | 11.7 | 95.6 | 65.9 |
| | | | Flr | 71.1 | 73.3 | 90.0 | 61.2 | 12.8 | 92.2 | 66.9 |
| | | | Combined | 80.6 | 87.2 | 89.4 | 68.5 | 22.2 | 94.4 | 73.8 |
| Live Cell Painting | DINOv3 | $N = 1$ | LFI | 78.1 | 59.4 | 68.3 | 45.5 | 10.6 | 82.2 | 57.5 |
| | | | Flr | 47.2 | 52.8 | 83.9 | 70.9 | 8.9 | 81.7 | 57.4 |
| | | | Combined | 70.2 | 60.0 | 86.1 | 77.0 | 12.2 | 87.2 | 65.3 |
| | | $N = 9$ | LFI | 74.4 | 77.8 | 76.7 | 47.3 | 6.1 | 85.6 | 61.5 |
| | | | Flr | 65.0 | 60.6 | 92.2 | 62.4 | 11.1 | 88.9 | 63.4 |
| | | | Combined | 73.9 | 58.3 | 92.8 | 67.9 | 13.9 | 92.2 | 66.5 |
| | | LCTP | LFI | 71.7 | 78.3 | 76.7 | 67.3 | 7.8 | 94.4 | 66.0 |
| | | | Flr | 68.3 | 53.3 | 88.3 | 69.7 | 5.6 | 97.8 | 63.8 |
| | | | Combined | 74.4 | 67.8 | 93.3 | 77.6 | 11.7 | 98.9 | 70.5 |

Table S6: Per-MoA classification accuracy (%) in U2OS cells for every configuration of the main accuracy table. Each MoA value is the fraction of that class's held-out compound wells assigned to the correct MoA; wells falling below the DMSO gate count as errors. All is the overall accuracy reported in the main table. LFI = label-free imaging; Combined = LFI together with fluorescence. Colour scales accuracy from 0 to 100 %.

| Assay | Features | Setting | Channels | AKT | CDK | HDAC | MAPK | PARP | TUB | All |
|---|---|---|---|---|---|---|---|---|---|---|
| Cell Painting | DINOv3 | $N = 1$ | LFI | 48.9 | 28.3 | 42.8 | 58.8 | 15.0 | 95.0 | 48.0 |
| | | | Flr | 51.7 | 58.3 | 69.4 | 78.2 | 13.3 | 94.4 | 60.7 |
| | | | Combined | 52.8 | 56.7 | 68.3 | 78.2 | 14.4 | 95.0 | 60.7 |
| | | $N = 9$ | LFI | 60.0 | 53.9 | 77.2 | 78.2 | 37.8 | 94.4 | 66.8 |
| | | | Flr | 55.0 | 76.7 | 81.7 | 84.8 | 35.0 | 96.1 | 71.4 |
| | | | Combined | 58.3 | 75.0 | 78.9 | 85.5 | 33.3 | 96.1 | 71.0 |
| | CellProfiler | $N = 1$ | Flr | 57.7 | 76.1 | 80.9 | 80.6 | 16.1 | 94.4 | 67.4 |
| | | $N = 9$ | Flr | 60.6 | 80.6 | 87.2 | 84.2 | 37.8 | 92.8 | 73.7 |
| ChromaLIVE | DINOv3 | $N = 1$ | LFI | 56.2 | 35.6 | 77.8 | 44.2 | 29.4 | 93.9 | 56.4 |
| | | | Flr | 55.1 | 45.6 | 95.0 | 45.5 | 37.2 | 88.9 | 61.5 |
| | | | Combined | 53.4 | 52.2 | 95.6 | 53.3 | 30.0 | 91.1 | 62.8 |
| | | $N = 9$ | LFI | 64.0 | 63.9 | 87.8 | 75.2 | 32.8 | 97.8 | 70.2 |
| | | | Flr | 55.1 | 54.4 | 94.4 | 55.2 | 25.0 | 91.7 | 62.7 |
| | | | Combined | 56.2 | 62.8 | 97.2 | 65.5 | 38.9 | 95.6 | 69.4 |
| | | LCTP | LFI | 65.0 | 57.8 | 85.0 | 80.0 | 35.6 | 99.4 | 70.3 |
| | | | Flr | 64.4 | 59.4 | 91.1 | 49.7 | 28.9 | 88.9 | 63.9 |
| | | | Combined | 66.1 | 70.0 | 96.7 | 66.1 | 32.8 | 95.6 | 71.3 |
| Live Cell Painting | DINOv3 | $N = 1$ | LFI | 52.8 | 22.2 | 74.4 | 31.5 | 11.1 | 91.7 | 47.5 |
| | | | Flr | 47.8 | 27.2 | 90.6 | 38.8 | 17.2 | 86.7 | 51.5 |
| | | | Combined | 57.8 | 35.6 | 92.2 | 50.3 | 17.2 | 87.8 | 56.9 |
| | | $N = 9$ | LFI | 61.7 | 37.2 | 84.4 | 53.3 | 17.2 | 95.0 | 58.2 |
| | | | Flr | 55.6 | 30.6 | 92.2 | 54.5 | 26.7 | 91.7 | 58.6 |
| | | | Combined | 58.3 | 38.9 | 93.9 | 63.0 | 29.4 | 91.7 | 62.5 |
| | | LCTP | LFI | 72.2 | 51.1 | 86.1 | 66.1 | 9.4 | 94.4 | 63.2 |
| | | | Flr | 46.7 | 31.7 | 93.3 | 52.1 | 25.6 | 88.3 | 56.3 |
| | | | Combined | 66.1 | 40.6 | 93.9 | 60.0 | 26.1 | 89.4 | 62.7 |

Figure S2 shows the same breakdown for the Combined channel group across all settings.

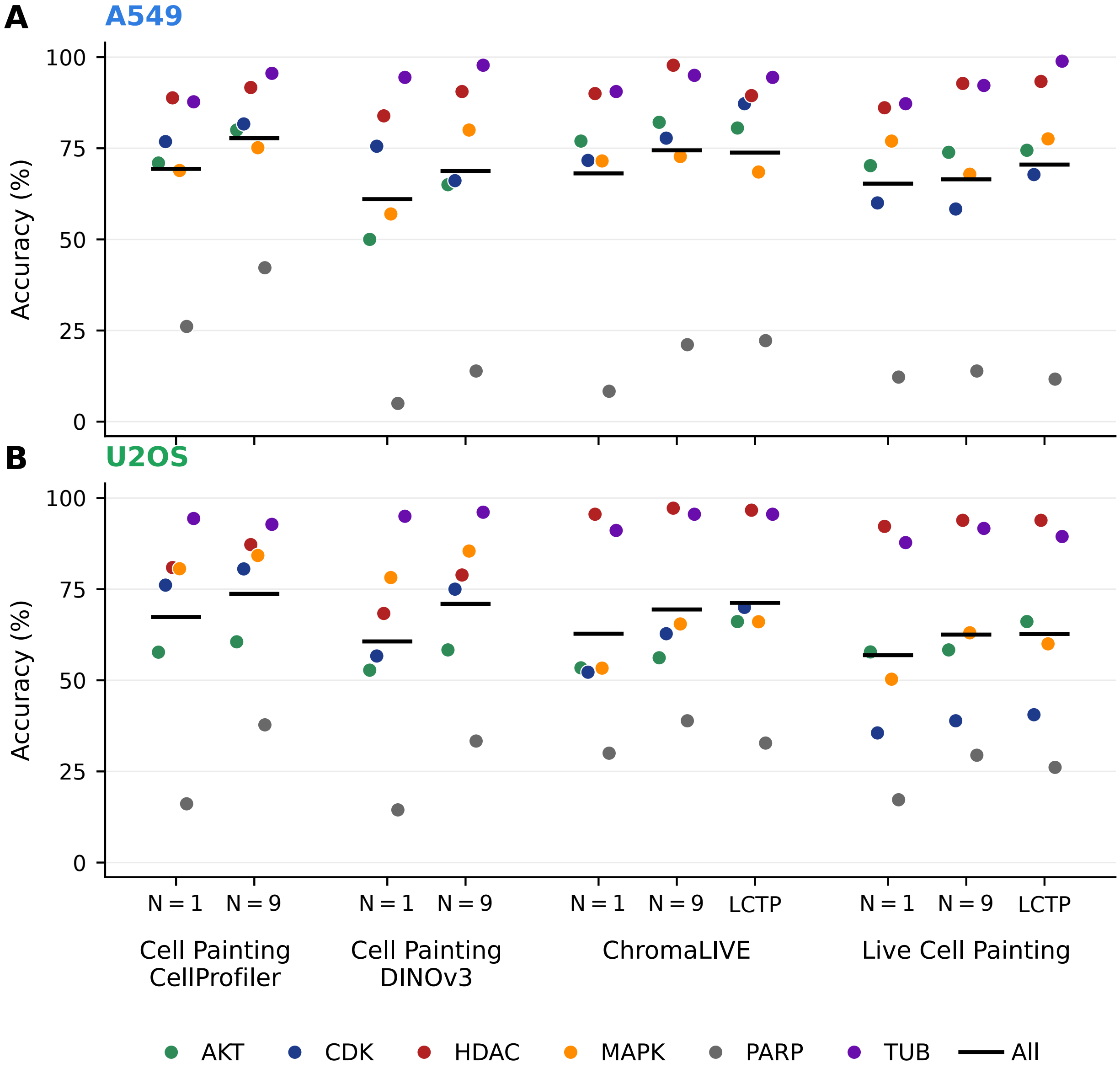

Figure S2: **Accuracy per MoA across assays and settings.** Accuracy per MoA for the Combined channel group (fluorescence only for CellProfiler) in A549 (A) and U2OS (B). Black bars mark the overall accuracy of each configuration.

The ordering of the classes is stable across configurations. Averaged over all 26 configurations per cell line, TUB (92.0 % in A549, 93.0 % in U2OS) and HDAC (85.8 % and 84.9 %) are classified near ceiling and PARP lowest (13.2 % and 25.9 %), never exceeding 42.2 % in any configuration. AKT, CDK and MAPK fall between, and it is in these three classes that the choice of assay, sampling depth and channel group changes the result most; CDK in U2OS ranges from 22.2 to 80.6 %.

#### S2.2 Confusion between classes

The confusion matrices of the nine-sample Combined configurations are shown in Figure S3.

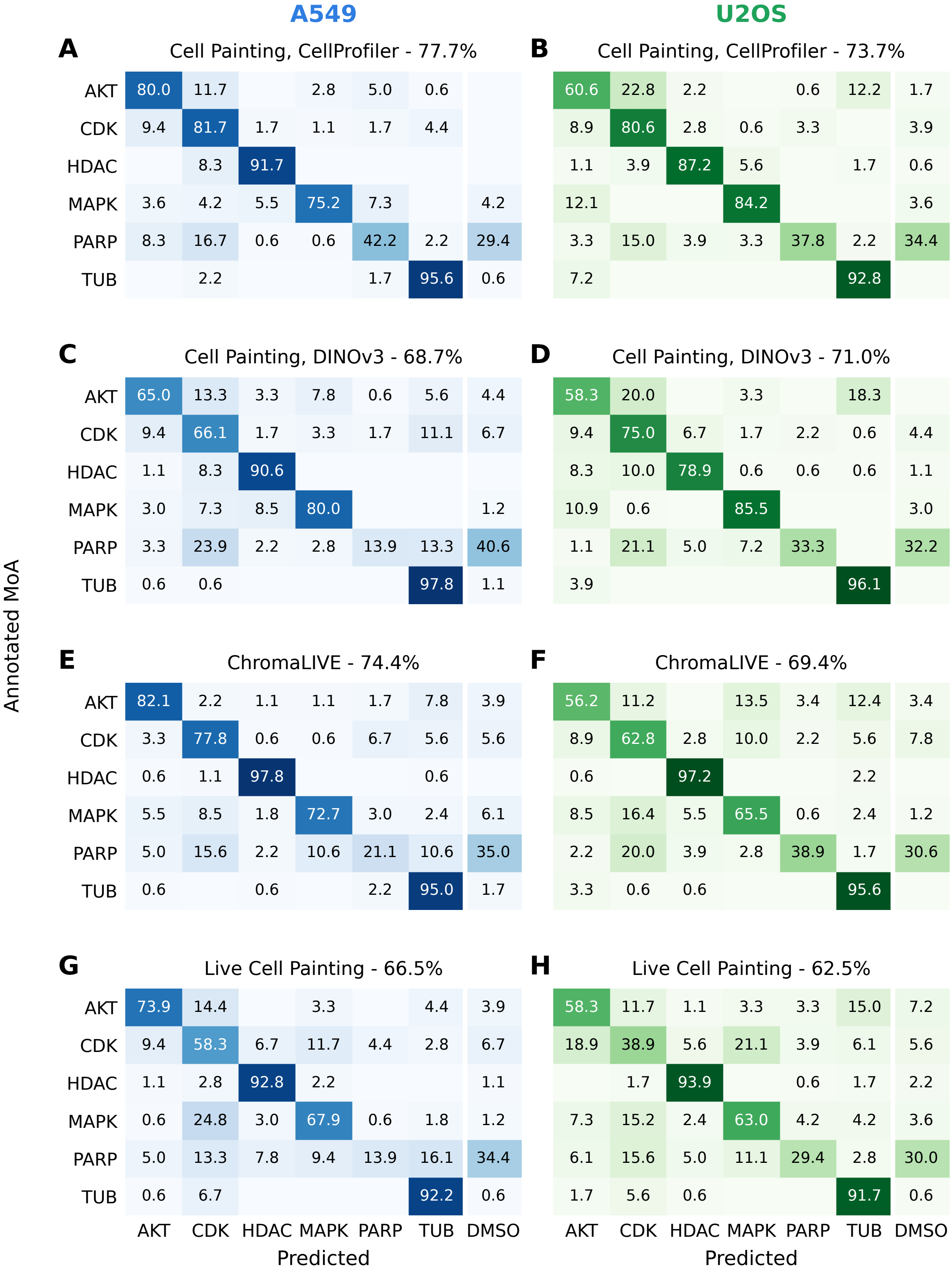

Figure S3: **Confusion matrices at $N = 9$.** Rows are the annotated MoA and columns the DMSO-gated prediction, as a percentage of the row; the DMSO column holds wells that did not exceed the detection limit of their highest-scoring MoA. Combined channel group (fluorescence only for CellProfiler) for A549 (A, C, E, G) and U2OS (B, D, F, H). Overall accuracy is given in each panel title.

Errors are not spread evenly over the classes. Between 22 and 34 % of all errors are wells assigned to DMSO, that is, wells whose strongest MoA score did not clear the detection limit, and for PARP inhibitors 29–41 % of wells fall below the gate. Among the MoA classes CDK is the most frequent wrong call: summed over the eight configurations, PARP, AKT and MAPK wells are more often assigned to CDK than to any other incorrect class, and CDK wells in turn most often to AKT. Individual configurations vary; in several, CDK wells are more often assigned to MAPK than to AKT.

##### S2.3 Accuracy per compound

Per-compound accuracies for the Combined channel group are listed in Tables S7 and S8; Supplementary Data 1 extends this to every configuration of main-text Table 3, including the single-modality channel groups.

Table S7: Per-compound classification accuracy (%) in A549 cells, for the Combined channel group (fluorescence only for CellProfiler). Each value is the fraction of a compound's held-out wells (five per plate on three plates; fewer where a live-cell well yielded no profile) assigned to its annotated MoA. Values for every configuration, including the single-modality channel groups, are given in Supplementary Data 1.

| Compound | Cell Painting | | Cell Painting | | ChromaLIVE | | | Live Cell Painting | | |
|---|---|---|---|---|---|---|---|---|---|---|
| | CellProfiler | | DINOv3 | | DINOv3 | | | DINOv3 | | |
| | $N$=1 | $N$=9 | $N$=1 | $N$=9 | $N$=1 | $N$=9 | LCTP | $N$=1 | $N$=9 | LCTP |
| **AKT** | | | | | | | | | | |
| 10-DEBC hydrochloride | 53 | 87 | 33 | 27 | 80 | 93 | 93 | 100 | 100 | 100 |
| Afuresertib (GSK2110183) | 93 | 100 | 100 | 100 | 100 | 100 | 100 | 100 | 100 | 100 |
| Buparlisib (BKM120) | 87 | 100 | 87 | 100 | 67 | 87 | 53 | 27 | 53 | 33 |
| Capivasertib (AZD5363) | 93 | 100 | 100 | 100 | 93 | 100 | 80 | 100 | 100 | 100 |
| CCT128930 | 93 | 100 | 53 | 73 | 100 | 100 | 100 | 100 | 100 | 100 |
| GSK690693 | 93 | 93 | 53 | 80 | 80 | 100 | 93 | 20 | 27 | 60 |
| Ipatasertib (GDC-0068) | 93 | 100 | 87 | 100 | 100 | 100 | 100 | 100 | 100 | 100 |
| Miransertib (ARQ-092) | 60 | 100 | 0 | 47 | 100 | 100 | 100 | 73 | 100 | 100 |
| OSU-03012 (AR-12) | 0 | 0 | 0 | 0 | 0 | 0 | 53 | 0 | 0 | 0 |
| PI-103 | 80 | 73 | 33 | 80 | 93 | 93 | 93 | 93 | 87 | 100 |
| Triciribine (NSC 154020) | 7 | 7 | 0 | 0 | 13 | 13 | 0 | 20 | 20 | 0 |
| Uprosertib (GSK2141795) | 93 | 100 | 53 | 73 | 87 | 93 | 100 | 100 | 100 | 100 |
| **CDK** | | | | | | | | | | |
| (R)-DRF053 dihydrochloride | 100 | 100 | 100 | 33 | 73 | 80 | 67 | 87 | 67 | 53 |
| Abemaciclib (LY2835219) | 87 | 100 | 93 | 100 | 100 | 100 | 100 | 73 | 67 | 93 |
| Aminopurvalanol A | 100 | 100 | 100 | 100 | 93 | 100 | 100 | 73 | 73 | 73 |
| BMS-265246 | 73 | 93 | 73 | 87 | 80 | 73 | 93 | 47 | 33 | 33 |
| LY2857785 | 82 | 100 | 80 | 100 | 67 | 73 | 100 | 80 | 67 | 100 |
| Palbociclib | 53 | 73 | 27 | 33 | 27 | 47 | 60 | 0 | 0 | 13 |
| PHA-793887 | 57 | 47 | 33 | 7 | 87 | 87 | 93 | 80 | 87 | 100 |
| Purvalanol A | 93 | 87 | 100 | 73 | 40 | 80 | 87 | 53 | 73 | 87 |
| RGB-286638 free base | 62 | 87 | 87 | 73 | 67 | 93 | 100 | 93 | 100 | 100 |
| Ribociclib (LEE011) | 73 | 93 | 93 | 93 | 73 | 67 | 87 | 47 | 47 | 47 |
| Roscovitine (CYC202) | 93 | 93 | 80 | 53 | 73 | 60 | 60 | 27 | 33 | 20 |
| Zotiraciclib | 31 | 7 | 40 | 40 | 80 | 73 | 100 | 60 | 53 | 93 |
| **HDAC** | | | | | | | | | | |
| Abexinostat (PCI-24781) | 0 | 0 | 0 | 0 | 87 | 93 | 100 | 53 | 67 | 60 |
| Droxinostat | 87 | 100 | 67 | 93 | 60 | 93 | 60 | 60 | 60 | 60 |
| M344 | 100 | 100 | 100 | 100 | 100 | 100 | 100 | 100 | 100 | 100 |
| Pyroxamide | 93 | 100 | 60 | 93 | 100 | 100 | 87 | 100 | 100 | 100 |
| RG2833 (RGFP109) | 100 | 100 | 100 | 100 | 100 | 100 | 100 | 93 | 100 | 100 |
| Ricolinostat (ACY-1215) | 100 | 100 | 93 | 100 | 87 | 100 | 93 | 80 | 87 | 100 |
| Scriptaid | 100 | 100 | 100 | 100 | 100 | 100 | 100 | 100 | 100 | 100 |

*Continued from previous page*

| Compound | Cell Painting | | Cell Painting | | ChromaLIVE | | | Live Cell Painting | | |
|---|---|---|---|---|---|---|---|---|---|---|
| | CellProfiler | | DINOv3 | | DINOv3 | | | DINOv3 | | |
| | $N$=1 | $N$=9 | $N$=1 | $N$=9 | $N$=1 | $N$=9 | LCTP | $N$=1 | $N$=9 | LCTP |
| Suberoyl bis-hydroxamic acid (SBHA) | 100 | 100 | 100 | 100 | 100 | 100 | 100 | 67 | 100 | 100 |
| Tacedinaline (CI994) | 100 | 100 | 93 | 100 | 93 | 100 | 100 | 100 | 100 | 100 |
| TC-H 106 | 93 | 100 | 93 | 100 | 93 | 93 | 93 | 100 | 100 | 100 |
| Tucidinostat (Chidamide) | 100 | 100 | 100 | 100 | 100 | 100 | 100 | 80 | 100 | 100 |
| UF010 | 93 | 100 | 100 | 100 | 60 | 93 | 40 | 100 | 100 | 100 |
| **MAPK** | | | | | | | | | | |
| Binimetinib (MEK162) | 80 | 100 | 100 | 93 | 100 | 100 | 100 | 100 | 93 | 100 |
| Cobimetinib (GDC-0973) | 100 | 100 | 53 | 100 | 87 | 87 | 100 | 100 | 67 | 93 |
| Doramapimod (BIRB 796) | 53 | 53 | 0 | 0 | 20 | 13 | 0 | 60 | 33 | 73 |
| EO 1428 | 0 | 0 | 0 | 67 | 0 | 7 | 0 | 0 | 0 | 0 |
| PH-797804 | 0 | 0 | 0 | 27 | 7 | 0 | 0 | 53 | 40 | 33 |
| SB 242235 | 100 | 100 | 73 | 100 | 100 | 100 | 100 | 80 | 80 | 93 |
| SB239063 | 100 | 100 | 100 | 100 | 100 | 100 | 100 | 100 | 100 | 100 |
| SKF-86002 | 67 | 93 | 33 | 93 | 80 | 100 | 60 | 100 | 93 | 93 |
| TAK-715 | 57 | 100 | 73 | 100 | 100 | 100 | 100 | 73 | 80 | 67 |
| Trametinib (GSK1120212) | 100 | 100 | 93 | 100 | 93 | 93 | 93 | 93 | 93 | 100 |
| Ulixertinib (BVD-523) | 100 | 80 | 100 | 100 | 100 | 100 | 100 | 87 | 67 | 100 |
| **PARP** | | | | | | | | | | |
| (20S)-Protopanaxadiol | 13 | 33 | 13 | 7 | 7 | 13 | 27 | 20 | 13 | 7 |
| AZD2461 | 20 | 20 | 0 | 7 | 13 | 27 | 53 | 7 | 40 | 13 |
| DR2313 | 33 | 40 | 7 | 27 | 0 | 20 | 20 | 47 | 33 | 0 |
| EB-47 dihydrochloride | 27 | 27 | 13 | 0 | 7 | 20 | 0 | 33 | 7 | 13 |
| Iniparib (BSI-201) | 20 | 53 | 27 | 13 | 0 | 7 | 0 | 20 | 0 | 7 |
| IWR-1-endo | 20 | 53 | 0 | 0 | 0 | 13 | 7 | 0 | 7 | 7 |
| ME0328 | 53 | 73 | 0 | 7 | 0 | 13 | 20 | 0 | 0 | 13 |
| Niraparib (MK-4827) | 13 | 40 | 0 | 0 | 0 | 13 | 0 | 7 | 7 | 7 |
| Rucaparib | 13 | 40 | 0 | 7 | 0 | 0 | 0 | 0 | 27 | 40 |
| Stenoparib (E7449) | 7 | 0 | 0 | 0 | 7 | 27 | 33 | 0 | 20 | 7 |
| Talazoparib (BMN 673) | 80 | 93 | 0 | 100 | 53 | 87 | 87 | 0 | 0 | 20 |
| Veliparib (ABT-888) | 13 | 33 | 0 | 0 | 13 | 13 | 20 | 13 | 13 | 7 |
| **TUB** | | | | | | | | | | |
| Albendazole (SKF-62979) | 100 | 100 | 93 | 100 | 100 | 100 | 100 | 93 | 100 | 100 |
| Colchicine (NSC 757) | 93 | 100 | 93 | 100 | 100 | 100 | 100 | 100 | 100 | 100 |
| Fenbendazole | 100 | 100 | 100 | 100 | 100 | 100 | 100 | 100 | 100 | 100 |
| Ixabepilone (BMS-247550) | 70 | 93 | 100 | 100 | 93 | 100 | 100 | 100 | 100 | 100 |
| Lexibulin (CYT997) | 75 | 87 | 93 | 100 | 100 | 100 | 100 | 93 | 80 | 100 |
| Mebendazole | 100 | 100 | 100 | 100 | 87 | 100 | 100 | 60 | 93 | 100 |
| Nocodazole (R17934) | 100 | 100 | 100 | 100 | 100 | 100 | 100 | 93 | 100 | 100 |
| Paclitaxel (NSC 125973) | 85 | 100 | 100 | 87 | 87 | 93 | 93 | 87 | 87 | 100 |
| Parbendazole | 53 | 73 | 80 | 87 | 20 | 47 | 40 | 33 | 60 | 87 |
| Vinblastine (NSC-49842) sulfate | 100 | 100 | 80 | 100 | 100 | 100 | 100 | 100 | 93 | 100 |
| Vincristine (NSC-67574) sulfate | 100 | 100 | 93 | 100 | 100 | 100 | 100 | 87 | 93 | 100 |
| Vinorelbine ditartrate (KW-2307) | 75 | 93 | 100 | 100 | 100 | 100 | 100 | 100 | 100 | 100 |

Table S8: Per-compound classification accuracy (%) in U2OS cells, for the Combined channel group (fluorescence only for CellProfiler). Each value is the fraction of a compound's held-out wells (five per plate on three plates; fewer where a live-cell well yielded no profile) assigned to its annotated MoA. Values for every configuration, including the single-modality channel groups, are given in Supplementary Data 1.

| Compound | Cell Painting | | Cell Painting | | ChromaLIVE | | | Live Cell Painting | | |
|---|---|---|---|---|---|---|---|---|---|---|
| | CellProfiler | | DINOv3 | | DINOv3 | | | DINOv3 | | |
| | $N$=1 | $N$=9 | $N$=1 | $N$=9 | $N$=1 | $N$=9 | LCTP | $N$=1 | $N$=9 | LCTP |
| **AKT** | | | | | | | | | | |
| 10-DEBC hydrochloride | 64 | 20 | 33 | 0 | 47 | 13 | 93 | 100 | 93 | 100 |
| Afuresertib (GSK2110183) | 87 | 100 | 100 | 100 | 100 | 100 | 100 | 100 | 100 | 100 |
| Buparlisib (BKM120) | 0 | 0 | 0 | 0 | 27 | 13 | 7 | 20 | 20 | 13 |

*Continued from previous page*

| Compound | Cell Painting | | Cell Painting | | ChromaLIVE | | | Live Cell Painting | | |
|---|---|---|---|---|---|---|---|---|---|---|
| | CellProfiler | | DINOv3 | | DINOv3 | | | DINOv3 | | |
| | $N$=1 | $N$=9 | $N$=1 | $N$=9 | $N$=1 | $N$=9 | LCTP | $N$=1 | $N$=9 | LCTP |
| Capivasertib (AZD5363) | 100 | 100 | 87 | 100 | 60 | 100 | 100 | 33 | 33 | 53 |
| CCT128930 | 100 | 100 | 100 | 100 | 73 | 100 | 100 | 100 | 100 | 100 |
| GSK690693 | 20 | 27 | 40 | 53 | 0 | 20 | 7 | 47 | 53 | 27 |
| Ipatasertib (GDC-0068) | 100 | 100 | 93 | 100 | 100 | 100 | 100 | 100 | 100 | 100 |
| Miransertib (ARQ-092) | 93 | 100 | 73 | 93 | 100 | 100 | 100 | 47 | 60 | 100 |
| OSU-03012 (AR-12) | 0 | 0 | 0 | 0 | 18 | 8 | 67 | 13 | 0 | 20 |
| PI-103 | 67 | 80 | 20 | 53 | 27 | 13 | 33 | 40 | 40 | 73 |
| Triciribine (NSC 154020) | 13 | 0 | 0 | 0 | 7 | 7 | 0 | 0 | 0 | 7 |
| Uprosertib (GSK2141795) | 47 | 100 | 87 | 100 | 73 | 93 | 87 | 93 | 100 | 100 |
| **CDK** | | | | | | | | | | |
| (R)-DRF053 dihydrochloride | 33 | 7 | 0 | 13 | 7 | 13 | 13 | 27 | 20 | 33 |
| Abemaciclib (LY2835219) | 93 | 93 | 73 | 80 | 40 | 27 | 73 | 40 | 20 | 33 |
| Aminopurvalanol A | 60 | 100 | 73 | 93 | 80 | 80 | 93 | 27 | 53 | 33 |
| BMS-265246 | 67 | 73 | 80 | 73 | 13 | 40 | 33 | 20 | 20 | 7 |
| LY2857785 | 100 | 100 | 73 | 100 | 80 | 93 | 93 | 93 | 100 | 100 |
| Palbociclib | 80 | 100 | 40 | 100 | 47 | 73 | 87 | 7 | 27 | 7 |
| PHA-793887 | 80 | 67 | 47 | 27 | 87 | 80 | 87 | 0 | 0 | 0 |
| Purvalanol A | 87 | 87 | 40 | 100 | 27 | 67 | 67 | 33 | 60 | 67 |
| RGB-286638 free base | 100 | 100 | 80 | 93 | 100 | 93 | 100 | 93 | 100 | 100 |
| Ribociclib (LEE011) | 73 | 93 | 53 | 100 | 60 | 80 | 80 | 40 | 20 | 7 |
| Roscovitine (CYC202) | 53 | 47 | 33 | 20 | 33 | 60 | 93 | 13 | 13 | 7 |
| Zotiraciclib | 87 | 100 | 87 | 100 | 53 | 47 | 20 | 33 | 33 | 93 |
| **HDAC** | | | | | | | | | | |
| Abexinostat (PCI-24781) | 38 | 67 | 27 | 0 | 93 | 87 | 100 | 73 | 87 | 100 |
| Droxinostat | 13 | 53 | 33 | 67 | 73 | 87 | 67 | 67 | 80 | 73 |
| M344 | 100 | 100 | 100 | 100 | 100 | 100 | 100 | 100 | 100 | 100 |
| Pyroxamide | 80 | 93 | 47 | 93 | 100 | 93 | 100 | 100 | 100 | 100 |
| RG2833 (RGFP109) | 100 | 100 | 100 | 100 | 100 | 100 | 100 | 93 | 93 | 100 |
| Ricolinostat (ACY-1215) | 100 | 100 | 93 | 100 | 93 | 100 | 100 | 100 | 100 | 100 |
| Scriptaid | 87 | 100 | 87 | 93 | 100 | 100 | 100 | 100 | 93 | 100 |
| Suberoyl bis-hydroxamic acid (SBHA) | 100 | 100 | 100 | 100 | 100 | 100 | 100 | 100 | 100 | 100 |
| Tacedinaline (CI994) | 93 | 100 | 73 | 100 | 100 | 100 | 100 | 100 | 100 | 100 |
| TC-H 106 | 100 | 100 | 80 | 93 | 93 | 100 | 100 | 93 | 100 | 100 |
| Tucidinostat (Chidamide) | 100 | 100 | 73 | 100 | 100 | 100 | 100 | 100 | 100 | 100 |
| UF010 | 40 | 33 | 7 | 0 | 93 | 100 | 93 | 80 | 73 | 53 |
| **MAPK** | | | | | | | | | | |
| Binimetinib (MEK162) | 100 | 100 | 87 | 100 | 33 | 40 | 60 | 13 | 20 | 0 |
| Cobimetinib (GDC-0973) | 87 | 100 | 87 | 100 | 60 | 80 | 67 | 67 | 87 | 53 |
| Doramapimod (BIRB 796) | 100 | 100 | 87 | 100 | 73 | 80 | 73 | 53 | 53 | 53 |
| EO 1428 | 13 | 0 | 7 | 13 | 20 | 40 | 33 | 20 | 20 | 33 |
| PH-797804 | 40 | 27 | 33 | 27 | 20 | 7 | 7 | 53 | 53 | 67 |
| SB 242235 | 100 | 100 | 100 | 100 | 80 | 93 | 93 | 53 | 87 | 87 |
| SB239063 | 93 | 100 | 93 | 100 | 27 | 40 | 27 | 40 | 53 | 47 |
| SKF-86002 | 87 | 100 | 100 | 100 | 33 | 73 | 80 | 60 | 87 | 67 |
| TAK-715 | 93 | 100 | 93 | 100 | 47 | 67 | 87 | 80 | 73 | 67 |
| Trametinib (GSK1120212) | 87 | 100 | 93 | 100 | 93 | 100 | 100 | 47 | 80 | 100 |
| Ulixertinib (BVD-523) | 87 | 100 | 80 | 100 | 100 | 100 | 100 | 67 | 80 | 87 |
| **PARP** | | | | | | | | | | |
| (20S)-Protopanaxadiol | 7 | 27 | 0 | 27 | 0 | 0 | 0 | 7 | 20 | 0 |
| AZD2461 | 40 | 73 | 13 | 13 | 20 | 47 | 33 | 13 | 13 | 13 |
| DR2313 | 20 | 33 | 7 | 40 | 0 | 27 | 7 | 7 | 13 | 7 |
| EB-47 dihydrochloride | 13 | 13 | 0 | 20 | 20 | 13 | 13 | 13 | 13 | 7 |
| Iniparib (BSI-201) | 0 | 7 | 7 | 7 | 0 | 13 | 20 | 13 | 7 | 0 |
| IWR-1-endo | 0 | 7 | 7 | 13 | 0 | 0 | 0 | 0 | 0 | 0 |
| ME0328 | 7 | 13 | 0 | 7 | 0 | 0 | 7 | 7 | 7 | 0 |
| Niraparib (MK-4827) | 60 | 93 | 53 | 93 | 47 | 47 | 27 | 27 | 67 | 73 |
| Rucaparib | 33 | 87 | 20 | 47 | 80 | 80 | 80 | 20 | 33 | 40 |
| Stenoparib (E7449) | 0 | 13 | 0 | 33 | 53 | 87 | 60 | 40 | 33 | 53 |
| Talazoparib (BMN 673) | 7 | 73 | 60 | 100 | 100 | 100 | 100 | 40 | 73 | 87 |

*Continued from previous page*

| Compound | Cell Painting | | Cell Painting | | ChromaLIVE | | | Live Cell Painting | | |
|---|---|---|---|---|---|---|---|---|---|---|
| | CellProfiler | | DINOv3 | | DINOv3 | | | DINOv3 | | |
| | $N$=1 | $N$=9 | $N$=1 | $N$=9 | $N$=1 | $N$=9 | LCTP | $N$=1 | $N$=9 | LCTP |
| Veliparib (ABT-888) | 7 | 13 | 7 | 0 | 40 | 53 | 47 | 20 | 73 | 33 |
| **TUB** | | | | | | | | | | |
| Albendazole (SKF-62979) | 100 | 100 | 100 | 100 | 100 | 100 | 100 | 100 | 100 | 100 |
| Colchicine (NSC 757) | 100 | 100 | 100 | 100 | 100 | 100 | 100 | 93 | 100 | 100 |
| Fenbendazole | 100 | 100 | 100 | 100 | 93 | 100 | 100 | 100 | 100 | 100 |
| Ixabepilone (BMS-247550) | 100 | 100 | 93 | 100 | 100 | 100 | 100 | 100 | 100 | 100 |
| Lexibulin (CYT997) | 100 | 100 | 100 | 100 | 53 | 53 | 53 | 0 | 27 | 0 |
| Mebendazole | 100 | 100 | 93 | 100 | 100 | 100 | 100 | 93 | 87 | 93 |
| Nocodazole (R17934) | 100 | 100 | 100 | 100 | 100 | 100 | 100 | 100 | 100 | 100 |
| Paclitaxel (NSC 125973) | 100 | 100 | 87 | 87 | 87 | 100 | 93 | 93 | 93 | 93 |
| Parbendazole | 40 | 13 | 73 | 67 | 60 | 93 | 100 | 80 | 93 | 87 |
| Vinblastine (NSC-49842) sulfate | 100 | 100 | 100 | 100 | 100 | 100 | 100 | 100 | 100 | 100 |
| Vincristine (NSC-67574) sulfate | 100 | 100 | 93 | 100 | 100 | 100 | 100 | 100 | 100 | 100 |
| Vinorelbine ditartrate (KW-2307) | 93 | 100 | 100 | 100 | 100 | 100 | 100 | 93 | 100 | 100 |

These are the values behind the compound-level results of main-text Sections 3.4 and 3.5.

##### S2.4 Cell-line dependence per compound

The aggregate cell-line effect (main-text Section 3.3) conceals large compound-level differences (Figure S4).

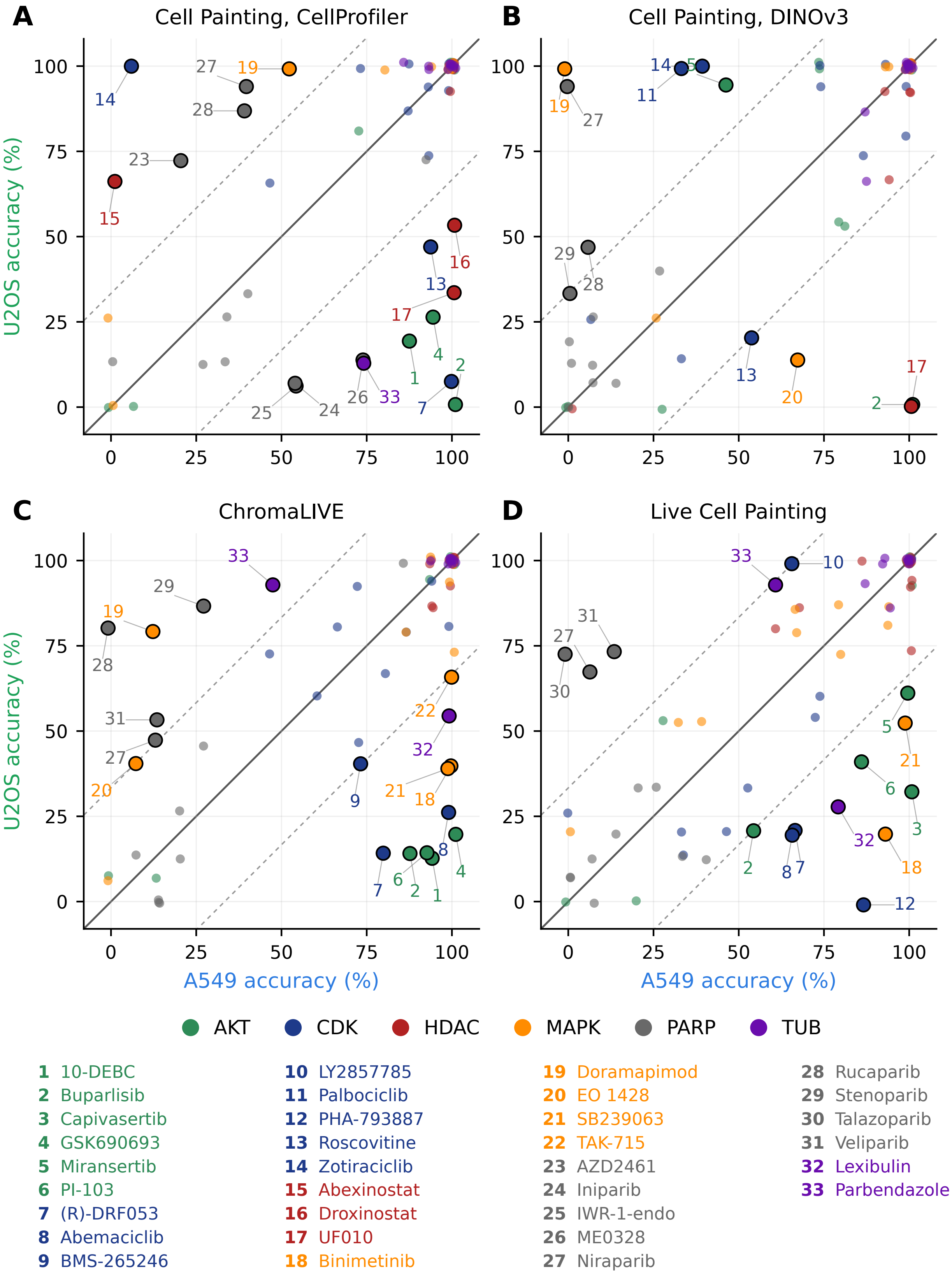

Figure S4: **Per-compound accuracy in A549 against U2OS.** Accuracy at $N = 9$ for the Combined channel group (fluorescence only for CellProfiler). Each point is one compound, coloured by MoA. The solid line is identity and the dashed lines $\pm 33.3$ percentage points, five of a compound's 15 wells; compounds on or outside the dashed lines are outlined and numbered, with names listed below the panels. A small jitter separates overlapping points.

Between 11 and 18 of the 71 compounds lie on or outside the dashed lines, that is, differ by at least 33.3 percentage points between the two cell lines in a dataset.

### S3 Sampling depth

#### S3.1 Accuracy against sampling depth

The main text compares profiles from one sample per well with profiles pooled from nine. Figure S5 adds intermediate and larger depths: four and five imaging sites in the fixed-cell assay, and five, 13, 15 and 17 timepoints in the live-cell assays, all centred on 48 h.

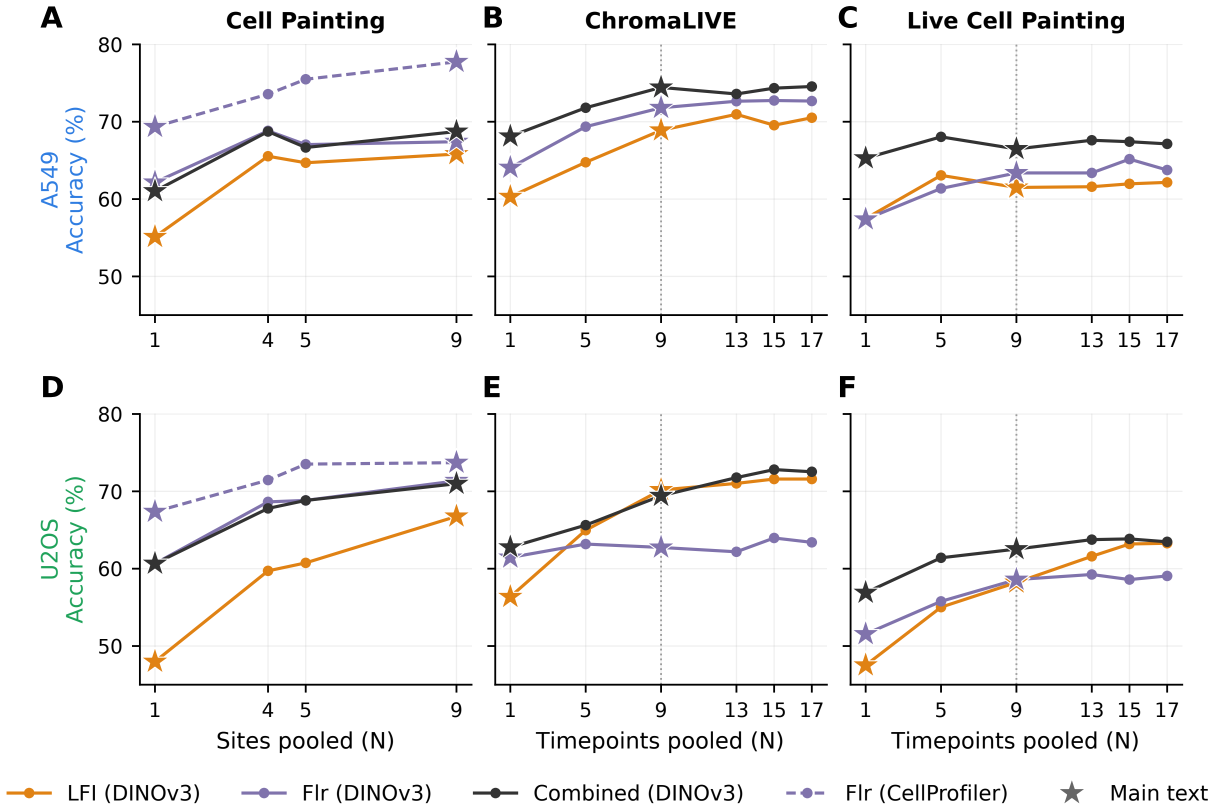

Figure S5: **Accuracy against sampling depth.** Accuracy per channel group in A549 (A–C) and U2OS (D–F). For fixed-cell Cell Painting (A, D) $N$ is the number of imaging sites pooled per well; $N = 4$ pools the four corner sites and $N = 5$ the five sites of the central cross of the $3 \times 3$ grid, so the two are disjoint sets of sites. For the live-cell assays (B, C, E, F) $N$ is the number of timepoints pooled by TA in a window centred on 48 h, from 44–52 h at $N = 5$ to 32–64 h at $N = 17$; the dotted line marks the nine-timepoint window (40–56 h) of the main text. Solid lines are DINOv3 and dashed lines CellProfiler features. Stars mark the values reported in main-text Table 3 ($N = 1$ and $N = 9$).

Most of the benefit of pooling is reached at moderate depth. In the fixed-cell assay, four corner sites raise accuracy by 7.49 points over a single site and five cross sites by 7.69 points, against 9.78 points for all nine sites (each positive in 8 of 8 configurations). Corner and cross sites differ by 0.19 points on average but by up to 2.1 points in individual configurations, which gives a sense of the variation that comes from the choice of sites alone. In the live-cell assays, accuracy keeps rising beyond nine timepoints, but by less with each step: 13 timepoints add 0.93 points over nine and 17 timepoints 1.33 points (positive in 12 of 12 configurations). Nine timepoints therefore capture

83 % of the mean gain reached at 17, over half the time window (16 instead of 32 h). ChromaLIVE fluorescence in U2OS is the exception and stays between 61.5 and 64.0 % at every depth.

#### S3.2 Per-compound effect of pooling

Pooling nine samples raises per-compound accuracy more often than it lowers it (Figure S6).

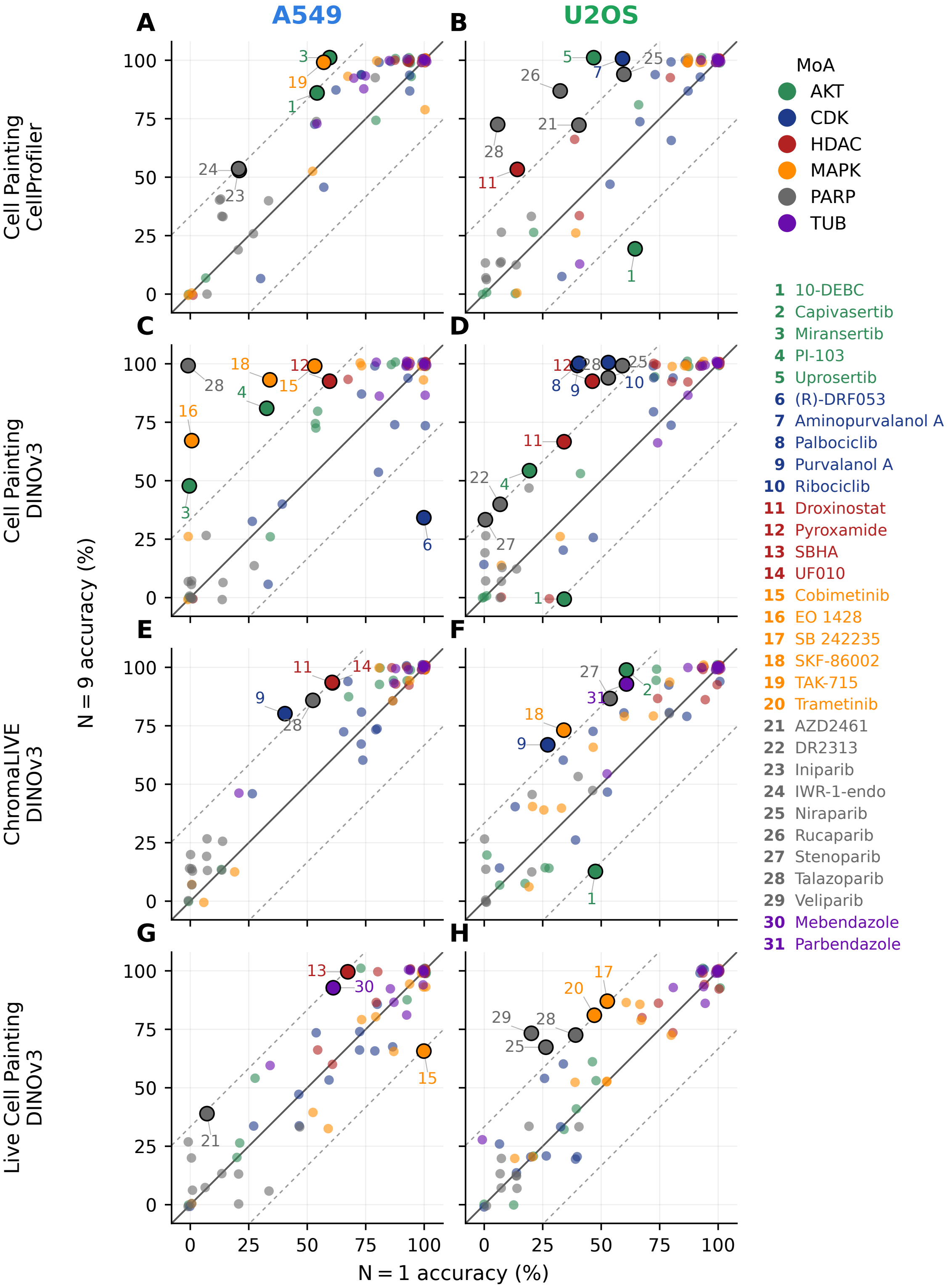

Figure S6: **Per-compound accuracy at $N = 1$ against $N = 9$.** Accuracy for the Combined channel group (fluorescence only for CellProfiler) in A549 (A, C, E, G) and U2OS (B, D, F, H). For fixed-cell Cell Painting $N = 9$ is nine imaging sites; for the live-cell assays it is TA over nine timepoints spanning 40–56 h. Each point is one compound, coloured by MoA. The solid line is identity and the dashed lines $\pm 33.3$ percentage points, five of a compound's 15 wells; compounds on or outside the dashed lines are outlined and numbered, with names listed on the right. A small jitter separates overlapping points.

Across the four datasets and both cell lines, 35–54 % of compounds are classified more accurately at $N = 9$ than at $N = 1$ and 11–20 % less accurately, with the remainder unchanged, mostly at ceiling.

##### S3.3 Where the Sampling-Depth Benefit Comes From

Because the $N = 1$ and $N = 9$ profiles describe the same wells (nine imaging sites in the fixed-cell assay, nine timepoints in the live-cell assays), training depth and validation depth can be varied independently: a model is trained on profiles of one depth and validated on profiles of the other. Cross-validation folds, preprocessing, model and DMSO gate are the same as in the main analysis; only the depth of the training or the validation profiles changes. Each of the 20 configurations therefore has four accuracies (Table S9).

Table S9: Training and validation depth crossed. Each configuration (assay × feature extractor × cell line × channel group) was trained at $N = 1$ or $N = 9$ and validated at $N = 1$ or $N = 9$; $\mathrm{A}_{t \to v}$ is the accuracy (%) of a model trained at depth $t$ and validated at depth $v$. $\Delta_{\text{train}}$ is the effect of training at $N = 9$ instead of $N = 1$, averaged over the two validation depths; $\Delta_{\text{val}}$ is the effect of validating at $N = 9$ instead of $N = 1$, averaged over the two training depths; $\Delta_{\text{int}}$ is the classical $2 \times 2$ interaction effect, half the difference between the validation-depth effect for models trained at $N = 9$ and for models trained at $N = 1$, so that all three effects are on the same scale. $\Delta_{\text{train}} + \Delta_{\text{val}} = \mathrm{A}_{9 \to 9} - \mathrm{A}_{1 \to 1}$. In the summary, Positive counts the configurations in which the contrast is above zero, $d$ is the paired Cohen's $d$ (mean of the per-configuration differences divided by their standard deviation), the 95 % CI is the mean ± 1.96 standard errors, and $p$ is from a two-sided Wilcoxon signed-rank test without correction for multiple comparisons.

| Assay | Cell line | Channels | Accuracy (%), train → validate | | | | Effect (pp) | | |
| --- | --- | --- | --- | --- | --- | --- | --- | --- | --- |
| | | | $\mathrm{A}_{1 \to 1}$ | $\mathrm{A}_{1 \to 9}$ | $\mathrm{A}_{9 \to 1}$ | $\mathrm{A}_{9 \to 9}$ | $\Delta_{\text{train}}$ | $\Delta_{\text{val}}$ | $\Delta_{\text{int}}$ |
| Cell Painting | A549 | LFI | 55.1 | 62.9 | 51.7 | 65.8 | -0.2 | +10.9 | +3.1 |
| | A549 | Flr | 62.2 | 65.3 | 57.7 | 67.4 | -1.2 | +6.4 | +3.3 |
| | A549 | Combined | 61.0 | 65.1 | 57.2 | 68.7 | -0.1 | +7.8 | +3.8 |
| | U2OS | LFI | 48.0 | 56.4 | 43.3 | 66.8 | +2.8 | +16.0 | +7.5 |
| | U2OS | Flr | 60.7 | 67.2 | 53.2 | 71.4 | -1.6 | +12.3 | +5.8 |
| | U2OS | Combined | 60.7 | 67.0 | 53.8 | 71.0 | -1.5 | +11.8 | +5.4 |
| Cell Painting (CellProfiler) | A549 | Flr | 69.3 | 74.2 | 68.5 | 77.7 | +1.3 | +7.1 | +2.2 |
| | U2OS | Flr | 67.4 | 74.5 | 62.1 | 73.7 | -3.0 | +9.3 | +2.2 |
| ChromaLIVE | A549 | LFI | 60.3 | 65.2 | 54.5 | 68.9 | -1.1 | +9.7 | +4.7 |
| | A549 | Flr | 64.1 | 65.2 | 46.4 | 71.8 | -5.6 | +13.3 | +12.1 |
| | A549 | Combined | 68.1 | 72.3 | 59.0 | 74.4 | -3.5 | +9.8 | +5.6 |
| | U2OS | LFI | 56.4 | 64.9 | 46.9 | 70.2 | -2.1 | +15.9 | +7.3 |
| | U2OS | Flr | 61.5 | 64.3 | 53.4 | 62.7 | -4.8 | +6.1 | +3.2 |
| | U2OS | Combined | 62.8 | 69.6 | 58.4 | 69.4 | -2.3 | +8.9 | +2.1 |
| Live Cell Painting | A549 | LFI | 57.5 | 61.5 | 46.3 | 61.5 | -5.6 | +9.6 | +5.6 |
| | A549 | Flr | 57.4 | 61.6 | 53.9 | 63.4 | -0.8 | +6.8 | +2.6 |
| | A549 | Combined | 65.3 | 67.3 | 58.9 | 66.5 | -3.6 | +4.8 | +2.8 |
| | U2OS | LFI | 47.5 | 51.5 | 40.9 | 58.2 | +0.1 | +10.6 | +6.7 |
| | U2OS | Flr | 51.5 | 54.2 | 48.1 | 58.6 | +0.5 | +6.6 | +3.9 |
| | U2OS | Combined | 56.9 | 58.2 | 53.0 | 62.5 | +0.2 | +5.4 | +4.1 |

Summary over the 20 configurations

| Contrast | Definition | Mean (pp) | 95 % CI | Positive | $d$ | $p$ |
| --- | --- | --- | --- | --- | --- | --- |
| Total | $\mathrm{A}_{9 \to 9} - \mathrm{A}_{1 \to 1}$ | +7.86 | [+6.09, +9.63] | 20/20 | +1.95 | $\mathbf{<0.001}$ |
| $\Delta_{\text{val}}$, trained at $N{=}1$ | $\mathrm{A}_{1 \to 9} - \mathrm{A}_{1 \to 1}$ | +4.75 | [+3.75, +5.75] | 20/20 | +2.09 | $\mathbf{<0.001}$ |
| $\Delta_{\text{val}}$, trained at $N{=}9$ | $\mathrm{A}_{9 \to 9} - \mathrm{A}_{9 \to 1}$ | +14.18 | [+11.88, +16.48] | 20/20 | +2.70 | $\mathbf{<0.001}$ |
| $\Delta_{\text{train}}$, validated at $N{=}1$ | $\mathrm{A}_{9 \to 1} - \mathrm{A}_{1 \to 1}$ | -6.31 | [-7.91, -4.72] | 0/20 | -1.73 | $\mathbf{<0.001}$ |
| $\Delta_{\text{train}}$, validated at $N{=}9$ | $\mathrm{A}_{9 \to 9} - \mathrm{A}_{1 \to 9}$ | +3.11 | [+1.82, +4.40] | 15/20 | +1.06 | $\mathbf{<0.001}$ |
| $\Delta_{\text{val}}$, main effect | mean of the two $\Delta_{\text{val}}$ rows | +9.46 | [+8.05, +10.88] | 20/20 | +2.93 | $\mathbf{<0.001}$ |
| $\Delta_{\text{train}}$, main effect | mean of the two $\Delta_{\text{train}}$ rows | -1.60 | [-2.58, -0.62] | 5/20 | -0.71 | **0.005** |
| $\Delta_{\text{int}}$ | $\frac{1}{2}[(\mathrm{A}_{9 \to 9} - \mathrm{A}_{9 \to 1}) - (\mathrm{A}_{1 \to 9} - \mathrm{A}_{1 \to 1})]$ | +4.71 | [+3.65, +5.78] | 20/20 | +1.94 | $\mathbf{<0.001}$ |

Validation depth accounts for most of the benefit. Validating at $N = 9$ instead of $N = 1$ raised accuracy in all 20 configurations, by 4.75 points for models trained at $N = 1$ and by 14.18 points for models trained at $N = 9$. Training at $N = 9$ added a further 3.11 points when validating at $N = 9$ (positive in 15 of 20), but lowered accuracy by 6.31 points when validating at $N = 1$ (negative in all 20). A model trained only on pooled profiles is poorly matched to the larger spread of single-sample profiles, and the DMSO gate, whose thresholds come from the validation profiles, adds to this. This mismatch is why the training-depth main effect, which averages over both validation depths, is slightly negative ($-1.60$ points) and is not informative on its own.

$A_{9\to9}$ exceeded $A_{1\to1}$ in all 20 configurations and was the highest of the four accuracies in 15 and tied with $A_{1\to9}$ in one. In the remaining four, $A_{1\to9}$ was higher by 0.2 to 1.6 points.

#### S3.4 Depth, statistic and position of temporal aggregation

TA in the main text pools the cells of nine timepoints (40–56 h) and summarises them by the per-feature median. Table S10 adds an intermediate depth of five timepoints (44–52 h) and, for the nine-timepoint population, replaces the median by MODZ, a mean in which each cell is weighted by its correlation with the other cells of the well.

Table S10: Depth and summary statistic of temporal aggregation. Single-timepoint accuracy (%) of live-cell profiles centred on 48 h with DINOv3 features. Profiles pool the cells of one timepoint ($N = 1$), five timepoints (44–52 h) or nine timepoints (40–56 h, as in the main text) and summarise them by the per-feature median, as throughout the paper. The last column instead summarises the nine-timepoint population by MODZ, a weighted mean in which each cell is weighted by its summed Pearson correlation with the other cells of the well. Differences are in percentage points.

| Assay | Cell line | Channels | Accuracy (%) | | | | Difference (pp) | | |
|---|---|---|---|---|---|---|---|---|---|
| | | | $N = 1$ | $N = 5$ | $N = 9$ | $N = 9$ MODZ | $N{=}5 - N{=}1$ | $N{=}9 - N{=}1$ | MODZ − median |
| ChromaLIVE | A549 | LFI | 60.3 | 64.8 | 68.9 | 69.4 | +4.5 | +8.6 | +0.5 |
| | A549 | Flr | 64.1 | 69.4 | 71.8 | 71.3 | +5.3 | +7.7 | -0.5 |
| | A549 | Combined | 68.1 | 71.8 | 74.4 | 75.3 | +3.7 | +6.3 | +0.8 |
| | U2OS | LFI | 56.4 | 65.0 | 70.2 | 68.4 | +8.6 | +13.8 | -1.8 |
| | U2OS | Flr | 61.5 | 63.2 | 62.7 | 62.4 | +1.7 | +1.3 | -0.4 |
| | U2OS | Combined | 62.8 | 65.6 | 69.4 | 69.5 | +2.9 | +6.7 | +0.1 |
| Live Cell Painting | A549 | LFI | 57.5 | 63.1 | 61.5 | 60.6 | +5.6 | +4.0 | -0.9 |
| | A549 | Flr | 57.4 | 61.4 | 63.4 | 62.8 | +4.0 | +6.0 | -0.6 |
| | A549 | Combined | 65.3 | 68.0 | 66.5 | 67.2 | +2.8 | +1.2 | +0.8 |
| | U2OS | LFI | 47.5 | 55.0 | 58.2 | 60.8 | +7.5 | +10.7 | +2.5 |
| | U2OS | Flr | 51.5 | 55.8 | 58.6 | 59.1 | +4.2 | +7.0 | +0.5 |
| | U2OS | Combined | 56.9 | 61.4 | 62.5 | 62.3 | +4.5 | +5.6 | -0.2 |
| $N = 5 - N = 1$ | | | mean +4.60 pp, CI [+3.50, +5.71], 12/12 positive, $d = +2.35$, $p = {<}\mathbf{0.001}$ | | | | | | |
| $N = 9 - N = 1$ | | | mean +6.58 pp, CI [+4.57, +8.60], 12/12 positive, $d = +1.85$, $p = {<}\mathbf{0.001}$ | | | | | | |
| $N = 9$ MODZ $- N = 9$ | | | mean +0.07 pp, CI [-0.54, +0.68], 6/12 positive, $d = +0.06$, $p = 0.987$ | | | | | | |

Pooling five timepoints raises accuracy by 4.60 points over $N = 1$ and pooling nine by 6.58 points (both positive in 12 of 12 configurations, $p < 0.001$), so accuracy in general increases with the number of pooled timepoints, although $N = 5$ exceeds $N = 9$ in 3 of the 12 configurations. MODZ and the median give the same accuracy (+0.07 points, 95 % CI $-0.54$ to $+0.68$, $p = 0.99$).

The 40–56 h window was chosen to centre TA on 48 h, the endpoint of the fixed-cell assay. Table S11 shifts the window 12 h earlier and 12 and 24 h later.

Table S11: Position of the temporal-aggregation window. Single-timepoint accuracy (%) of live-cell TA profiles, each pooling the nine timepoints of a 16 h window, with DINOv3 features. 40–56 h is the window used throughout the paper, centred on the 48 h fixed-cell endpoint; $\Delta$ columns are differences from it in percentage points. Acquisition ended at 72 h on most plates (74 h on two Live Cell Painting plates and 92 h on two ChromaLIVE plates), so the 64–80 h window pools five or six timepoints for Live Cell Painting and five or nine for ChromaLIVE, and fewer in wells without a profile at some timepoints.

| Assay | Cell line | Channels | Accuracy (%), TA window | | | | Difference (pp) | | |
|---|---|---|---|---|---|---|---|---|---|
| | | | 28–44 h | 40–56 h | 52–68 h | 64–80 h | $\Delta$ 28–44 | $\Delta$ 52–68 | $\Delta$ 64–80 |
| ChromaLIVE | A549 | LFI | 68.5 | 68.9 | 68.6 | 68.6 | -0.4 | -0.3 | -0.3 |
| | A549 | Flr | 70.1 | 71.8 | 71.8 | 70.0 | -1.7 | +0.0 | -1.9 |
| | A549 | Combined | 73.6 | 74.4 | 72.7 | 70.5 | -0.8 | -1.8 | -3.9 |
| | U2OS | LFI | 69.0 | 70.2 | 68.6 | 67.8 | -1.2 | -1.6 | -2.4 |
| | U2OS | Flr | 65.2 | 62.7 | 64.7 | 65.8 | +2.5 | +1.9 | +3.1 |
| | U2OS | Combined | 71.9 | 69.4 | 72.6 | 70.0 | +2.5 | +3.1 | +0.5 |
| Live Cell Painting | A549 | LFI | 64.4 | 61.5 | 60.5 | 57.9 | +2.9 | -1.0 | -3.6 |
| | A549 | Flr | 60.8 | 63.4 | 66.6 | 62.7 | -2.6 | +3.2 | -0.6 |
| | A549 | Combined | 68.9 | 66.5 | 66.9 | 66.9 | +2.4 | +0.4 | +0.4 |
| | U2OS | LFI | 61.7 | 58.2 | 59.6 | 56.6 | +3.5 | +1.4 | -1.6 |
| | U2OS | Flr | 58.7 | 58.6 | 59.2 | 57.6 | +0.1 | +0.6 | -1.0 |
| | U2OS | Combined | 60.7 | 62.5 | 62.8 | 61.1 | -1.9 | +0.3 | -1.4 |
| 28–44 h − 40–56 h | | | mean +0.44 pp, CI [-0.79, +1.66], 6/12 positive, $d = +0.20$, $p = 0.519$ | | | | | | |
| 52–68 h − 40–56 h | | | mean +0.52 pp, CI [-0.40, +1.45], 8/12 positive, $d = +0.32$, $p = 0.301$ | | | | | | |
| 64–80 h − 40–56 h | | | mean -1.06 pp, CI [-2.14, +0.02], 3/12 positive, $d = -0.55$, $p = 0.064$ | | | | | | |

None of the shifts changes the average accuracy significantly ($+0.44$, $+0.52$ and $-1.06$ points; $p = 0.52$, $0.30$ and $0.064$). The latest window also pools fewer timepoints on the plates whose acquisition ended before 80 h. Whether the best window differs between MoAs or individual compounds was not examined here.

### S4 Temporal profiling

#### S4.1 Temporal profiling against temporal aggregation, per compound

LCTP and nine-timepoint TA reach the same accuracy on average (main-text Section 3.3) but not on the same compounds (Figure S7).

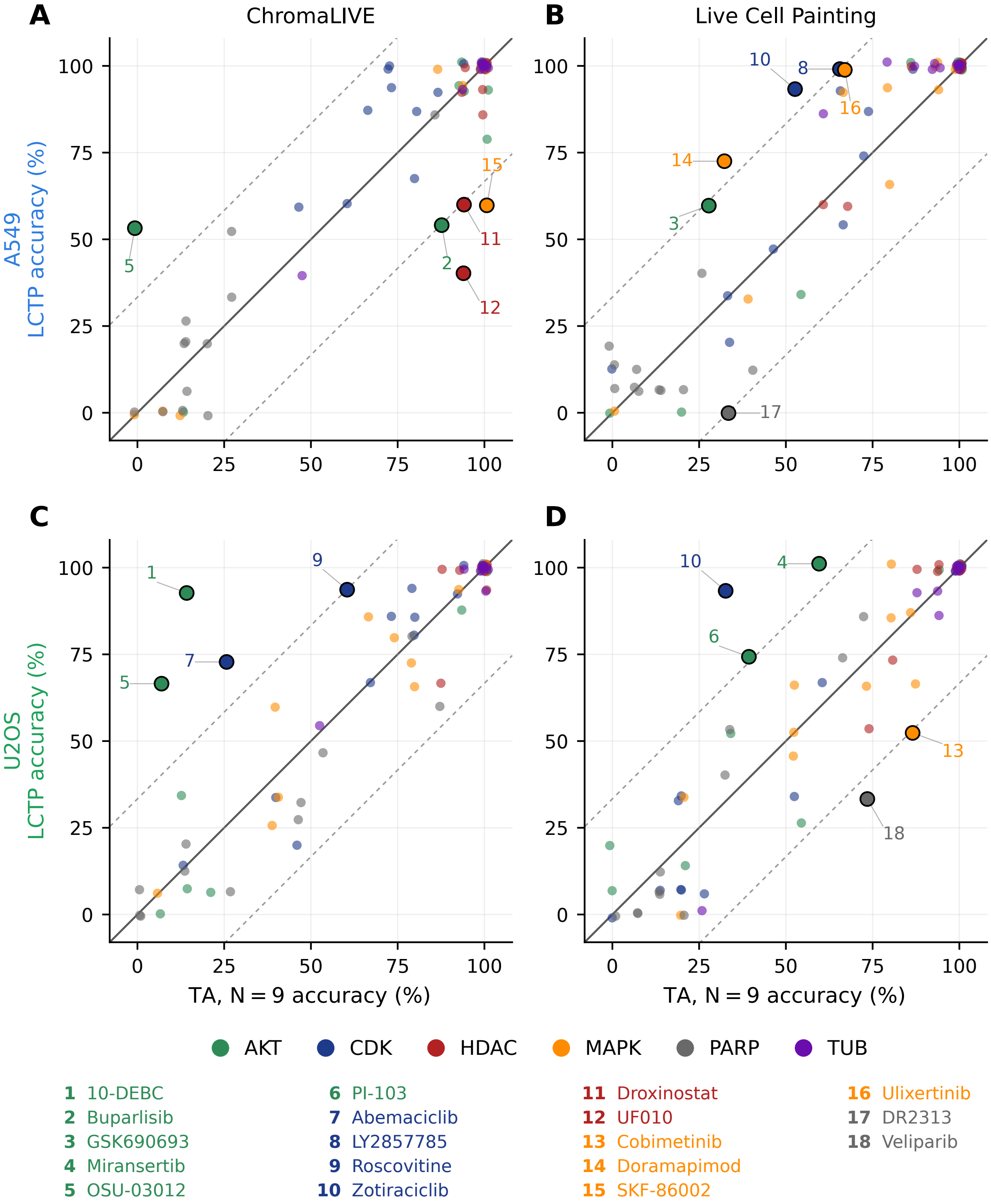

Figure S7: **Temporal profiling against temporal aggregation, per compound.** Accuracy under LCTP against nine-timepoint TA (40–56 h) for the Combined channel group in A549 (A, B) and U2OS (C, D). Each point is one compound, coloured by MoA. The solid line is identity and the dashed lines ±33.3 percentage points, five of a compound's 15 wells; compounds on or outside the dashed lines are outlined and numbered, with names listed below the panels. A small jitter separates overlapping points.

LCTP is better than TA for 24 % of compounds and worse for 25 % under ChromaLIVE, and better for 34 % and worse for 24 % under live-cell Cell Painting. Under ChromaLIVE OSU-03012 is among the largest gains in both cell lines, consistent with a phenotype that is visible only before the population is depleted (Figure S1).

#### S4.2 Temporal aggregation within LCTP

LCTP is applied to the unaggregated time series in the main text. Table S12 repeats it after pooling five or nine consecutive timepoints into each profile.

Table S12: LCTP accuracy (%) at three pooling widths, for the live-cell assays with DINOv3 features. All columns are LCTP; $N$ is the number of consecutive timepoints pooled into each profile before LCTP is applied, so $N = 1$ is the unaggregated time series used in the main text. $\Delta N = 5$ and $\Delta N = 9$ are the differences from $N = 1$ in percentage points.

| Assay | Cell line | Channels | $N = 1$ | $N = 5$ | $N = 9$ | $\Delta\ N = 5$ | $\Delta\ N = 9$ |
| --- | --- | --- | --- | --- | --- | --- | --- |
| ChromaLIVE | A549 | LFI | 65.9 | 68.5 | 70.1 | +2.6 | +4.2 |
| ChromaLIVE | A549 | Flr | 66.9 | 69.0 | 69.3 | +2.2 | +2.4 |
| ChromaLIVE | A549 | Combined | 73.8 | 73.1 | 74.0 | -0.7 | +0.2 |
| ChromaLIVE | U2OS | LFI | 70.3 | 70.3 | 70.7 | +0.0 | +0.4 |
| ChromaLIVE | U2OS | Flr | 63.9 | 65.4 | 65.7 | +1.4 | +1.8 |
| ChromaLIVE | U2OS | Combined | 71.3 | 72.1 | 73.9 | +0.8 | +2.6 |
| Live Cell Painting | A549 | LFI | 66.0 | 67.6 | 67.9 | +1.6 | +1.9 |
| Live Cell Painting | A549 | Flr | 63.8 | 63.8 | 64.8 | +0.1 | +1.0 |
| Live Cell Painting | A549 | Combined | 70.5 | 69.9 | 69.4 | -0.7 | -1.1 |
| Live Cell Painting | U2OS | LFI | 63.2 | 64.8 | 63.9 | +1.6 | +0.8 |
| Live Cell Painting | U2OS | Flr | 56.3 | 56.4 | 57.4 | +0.1 | +1.0 |
| Live Cell Painting | U2OS | Combined | 62.7 | 62.1 | 63.4 | -0.7 | +0.7 |
| Mean $N = 5 - N = 1$ | | | +0.70 pp, CI [+0.05, +1.36], 8/12 positive, $d = +0.61$, $p = 0.066$ | | | | |
| Mean $N = 9 - N = 1$ | | | +1.32 pp, CI [+0.54, +2.10], 11/12 positive, $d = +0.96$, $p = \mathbf{0.009}$ | | | | |

Pooling raises LCTP accuracy by 0.7 and 1.3 percentage points on average. Only the nine-timepoint difference is nominally significant ($p = 0.066$ and $p = 0.009$, without correction for multiple comparisons), and both are far smaller than the 4.6 and 6.6 points the same pooling adds at a single timepoint (Table S10), as LCTP already predicts at every timepoint and smooths the resulting Eq. profile.

### S5 DMSO gate

All accuracies in the paper are DMSO-gated: a well is assigned to its highest-scoring MoA only if that score exceeds the 90th percentile of the same score over the DMSO controls, and is otherwise called DMSO (main-text Section 2.11). Table S13 compares accuracy without the gate, with the gate used in the paper ($q = 0.90$) and with a stricter gate ($q = 0.95$), together with the percentage of compound wells assigned to DMSO at each gate.

Table S13: Effect of the DMSO gate on classification accuracy. Ungated assigns every compound well to its highest-scoring MoA. With a gate at quantile $q$, a well is assigned to its highest-scoring MoA only if that score exceeds the $q$-quantile of the same score over the held-out DMSO wells, and to DMSO otherwise; $q = 0.90$ is used throughout the paper. Called DMSO is the percentage of compound wells assigned to DMSO. Chance level is 16.7 % ungated.

| | | | | A549 | | | | | U2OS | | | | |
|---|---|---|---|---|---|---|---|---|---|---|---|---|---|
| Assay | Features | Setting | Channels | Accuracy (%) | | | Called DMSO (%) | | Accuracy (%) | | | Called DMSO (%) | |
| | | | | Ungated | $q$=0.90 | $q$=0.95 | $q$=0.90 | $q$=0.95 | Ungated | $q$=0.90 | $q$=0.95 | $q$=0.90 | $q$=0.95 |
| Cell Painting | DINOv3 | $N = 1$ | LFI | 60.2 | 55.1 | 53.5 | 10.6 | 14.7 | 56.2 | 48.0 | 42.3 | 17.5 | 30.9 |
| | | | Flr | 67.2 | 62.2 | 60.3 | 9.4 | 14.3 | 65.2 | 60.7 | 58.4 | 9.9 | 14.0 |
| | | | Combined | 66.6 | 61.0 | 59.4 | 9.5 | 13.2 | 65.5 | 60.7 | 57.7 | 11.4 | 16.3 |
| | | $N = 9$ | LFI | 74.7 | 65.8 | 63.8 | 13.8 | 17.7 | 70.4 | 66.8 | 64.8 | 7.0 | 10.4 |
| | | | Flr | 74.9 | 67.4 | 66.9 | 10.0 | 11.3 | 76.7 | 71.4 | 70.0 | 7.1 | 9.2 |
| | | | Combined | 75.3 | 68.7 | 67.7 | 9.1 | 10.9 | 76.2 | 71.0 | 70.0 | 6.9 | 8.6 |
| | CellProfiler | $N = 1$ | Flr | 76.1 | 69.3 | 65.4 | 9.4 | 15.2 | 72.5 | 67.4 | 65.3 | 9.1 | 14.0 |
| | | $N = 9$ | Flr | 82.1 | 77.7 | 76.7 | 5.7 | 7.5 | 77.8 | 73.7 | 72.5 | 7.4 | 9.4 |
| ChromaLIVE | DINOv3 | $N = 1$ | LFI | 68.2 | 60.3 | 57.7 | 14.5 | 21.6 | 62.9 | 56.4 | 52.1 | 14.5 | 26.6 |
| | | | Flr | 72.4 | 64.1 | 63.3 | 16.2 | 18.5 | 64.8 | 61.5 | 58.6 | 8.7 | 14.5 |
| | | | Combined | 76.7 | 68.1 | 67.4 | 15.7 | 17.7 | 68.5 | 62.8 | 60.3 | 11.5 | 17.1 |
| | | $N = 9$ | LFI | 75.0 | 68.9 | 68.0 | 9.4 | 11.3 | 74.1 | 70.2 | 67.7 | 8.4 | 14.1 |
| | | | Flr | 77.5 | 71.8 | 71.1 | 10.6 | 12.9 | 67.6 | 62.7 | 61.4 | 8.5 | 12.0 |
| | | | Combined | 79.6 | 74.4 | 73.4 | 8.7 | 10.7 | 72.6 | 69.4 | 67.3 | 7.2 | 10.6 |
| | | LCTP | LFI | 75.2 | 65.9 | 65.6 | 15.1 | 16.0 | 77.0 | 70.3 | 69.6 | 10.0 | 11.7 |
| | | | Flr | 74.9 | 66.9 | 65.9 | 13.9 | 17.1 | 68.7 | 63.9 | 63.0 | 8.0 | 10.0 |
| | | | Combined | 82.0 | 73.8 | 72.7 | 13.7 | 15.7 | 76.4 | 71.3 | 70.3 | 7.3 | 9.1 |
| Live Cell Painting | DINOv3 | $N = 1$ | LFI | 65.8 | 57.5 | 54.8 | 19.5 | 25.5 | 56.4 | 47.5 | 44.9 | 24.6 | 31.6 |
| | | | Flr | 65.4 | 57.4 | 55.9 | 16.9 | 21.1 | 59.4 | 51.5 | 48.3 | 16.3 | 24.7 |
| | | | Combined | 72.2 | 65.3 | 64.3 | 13.1 | 16.2 | 63.3 | 56.9 | 54.2 | 13.0 | 20.0 |
| | | $N = 9$ | LFI | 68.4 | 61.5 | 57.7 | 11.9 | 17.6 | 64.0 | 58.2 | 55.4 | 13.3 | 20.3 |
| | | | Flr | 70.1 | 63.4 | 61.9 | 10.4 | 14.2 | 63.4 | 58.6 | 56.4 | 9.9 | 14.8 |
| | | | Combined | 71.4 | 66.5 | 65.5 | 8.1 | 10.0 | 66.9 | 62.5 | 60.8 | 8.3 | 12.0 |
| | | LCTP | LFI | 77.5 | 66.0 | 65.8 | 20.8 | 21.7 | 70.4 | 63.2 | 61.9 | 12.7 | 16.6 |
| | | | Flr | 73.5 | 63.8 | 63.4 | 15.4 | 16.3 | 65.0 | 56.3 | 54.3 | 14.3 | 16.9 |
| | | | Combined | 80.8 | 70.5 | 69.3 | 14.1 | 15.8 | 70.2 | 62.7 | 62.1 | 13.0 | 13.8 |

The gate at $q = 0.90$ lowers mean accuracy from 73.2 to 65.9 % in A549 and from 68.2 to 62.5 % in U2OS, assigning on average 12.5 and 11.0 % of compound wells to DMSO (5.7–24.6 % across configurations). At $q = 0.95$, 15.6 and 15.7 % of compound wells are assigned to DMSO (7.5–31.6 %) and accuracy is a further 1.4 and 2.2 points lower.
